# Inert decoy lipid nanoparticles for safer RNA therapies

**DOI:** 10.64898/2026.12.08.772329

**Authors:** Savan K. Patel, Daniel M. Kim, Kasturi Chakraborty, Vardhman Kumar, Susanna K. Elledge, Lucía Castelló-Pedrero, Heather E. Fleming, Sangeeta N. Bhatia

## Abstract

Given the central role the liver plays in several biological processes, gene therapies targeting the liver have emerged over the past decade as a promising modality to treat conditions ranging from cardiovascular disease to metabolic disorders. Several nanomedicine approaches have been developed to deliver these gene therapies to the liver parenchyma, hepatocytes, *in vivo*. Amongst those approaches, mRNA-loaded lipid nanoparticles (mRNA-LNPs) have seen the most clinical adoption in recent years. However, mRNA-LNPs are not without toxicity concerns. In several early-stage clinical studies, doses that achieve therapeutic efficacy are often associated with elevations in hepatic transaminases, sometimes resulting in dose-limiting toxicities and limiting clinical translation. This hepatotoxicity is caused, in part, by the rapid sequestration of mRNA-LNPs by Kupffer cells, liver-resident phagocytes that produce inflammatory responses and reduce the delivery of gene therapies to hepatocytes. While some approaches have been proposed to enable the evasion of these phagocytes and thereby improve on-target efficacy, they require high doses, act systemically, or produce modest improvements in hepatocyte delivery. Therefore, there exists a need for more effective strategies to shift mRNA-LNPs away from Kupffer cells and towards hepatocytes without eliciting additional toxicity. Here, we present Decoy Inert Vehicles for Enhanced RNA Translation (DIVERT) – a strategy involving the co-administration of cargo-free lipid nanoparticles alongside mRNA-loaded LNPs to improve the efficacy of hepatocyte-directed gene therapies without additional toxicity. First, we identify an optimized decoy nanoparticle formulation (DIVERT-NP) with a reduced amount of ionizable lipid as compared to its mRNA-loaded counterpart. DIVERT-NP is designed to effectively compete with mRNA-LNPs for cellular uptake *in vivo* without driving endosomal escape, a precursor of LNP-associated cytotoxicity. Next, we demonstrate that co-administration of DIVERT-NP rapidly shifts mRNA-LNP from Kupffer cells to hepatocyte populations and improves hepatic protein production through near-quantitative competition for uptake. We further demonstrate that effective redistribution of mRNA-LNP by DIVERT correlates with the maintenance of a protein corona profile, specifically the presence of opsonins and apolipoproteins, comparable to its mRNA-LNP counterpart. Finally, we demonstrate that this approach can double the production of secreted protein in a model of protein replacement therapy and can increase the gene editing efficiency of a Cas9-based therapy by more than double without additional hepatotoxicity. We present DIVERT-NP co-administration as a safe and generalizable approach to improve the efficacy of mRNA-LNP for gene therapies without additional hepatotoxicity, thereby decoupling toxicity and efficacy of mRNA-LNPs.

## Introduction

Liver-directed gene therapies have been used to treat several disorders ranging from metabolic enzyme deficiencies to cardiovascular disease^1^. To this end, many approaches have been employed to administer such therapies to the liver *in vivo*^2^. In particular, mRNA-loaded lipid nanoparticles (mRNA-LNPs) have proven to be highly effective at delivering nucleic acids encoding therapeutic effector proteins to the cytosol of liver parenchymal cells, or hepatocytes^3–5^. To achieve such intracellular delivery, mRNA-LNPs principally rely on ionizable lipids to encapsulate nucleic acids, enable cellular uptake, and facilitate escape of nucleic acid cargos from the endosome and into the cytosol^6^. Significant research has been conducted in the field of nanomedicine to identify potent ionizable lipids and optimize LNP formulations to maximize intracellular delivery of nucleic acid cargo^7^. Such advances have enabled the use of mRNA-LNPs to replace missing enzymes, secrete biologically active proteins into circulation, and perform somatic gene editing *in vivo*^8,9^.

Despite their preclinical success in such applications, mRNA-LNPs often require high doses to achieve therapeutic efficacy and remain associated with immunogenicity concerns, limiting their clinical translation^10^. Upon systemic administration, mRNA-LNPs traffic rapidly to the liver sinusoids, where they first engage tissue-resident macrophages called Kupffer cells^10–12^. Kupffer cells are particularly efficient at phagocytosis and clearance of exogenously introduced nanoparticles despite being relatively inefficient at translating mRNA cargo into therapeutic protein. As such, the large population of mRNA-LNPs that are phagocytosed by Kupffer cells is often viewed as a wasted portion of the dose^13^. Moreover, upon phagocytosis, LNPs can trigger toll-like receptors (TLRs) in Kupffer cells and elicit an inflammatory immune response^14–17^. In addition to innate immune activation through pattern recognition receptors, ionizable lipid-mediated endosomal escape in target (e.g., hepatocytes) and non-target cells (e.g., Kupffer cells) has been shown to generate inflammation due to the release of acidified endosomal contents into the cytosol through irreparable endosomal pores^18^. The combination of these various immune responses can lead to diffuse liver inflammation in a dose-dependent manner, manifesting in elevated hepatocyte-derived transaminases^19,20^. Thus, mRNA-LNPs that reach Kupffer cells are simultaneously ineffective and immunogenic. For certain high-dose applications, namely gene editing, Kupffer cell sequestration limits therapeutic efficacy and promotes immune-mediated toxicity. Recent clinical trials involving LNP-mediated delivery of gene editors to the liver (e.g., Verve’s PCSK9 editing program, Intellia’s NTLA-2001) have observed transient liver enzyme elevations in several patients, indicating hepatic stress, and in some cases, significant enough toxicity to warrant trial pauses^21–23^. Critically, the dose-toxicity relationship is inextricable: high doses that achieve efficacy also tend to cause hepatotoxicity. Therefore, there exists a need to decouple the immune-mediated toxicity and hepatocyte-directed efficacy of mRNA-LNPs for gene editing applications.

Several approaches have been proposed for advancing the clinical viability of mRNA-LNPs for gene editing applications. Some groups have focused on developing more potent, hepatocyte-targeted ionizable lipids to enable higher efficacy of mRNA therapeutics at lower doses^24–28^. However, these potent ionizable lipids operate predominantly through improved escape from the acidifying endosome, a process that often still generates a pro-inflammatory response and cytotoxicity^18,29,30^. A second class of approaches involves reducing Kupffer cell uptake of LNPs to enable accumulation of LNPs in hepatocytes. For example, it has been shown that pre-administration of anionic liposome formulation has been shown to saturate the endocytic capacity of Kupffer cells, thereby preventing their uptake of subsequently delivered LNPs^31,32^. This approach has been shown to modestly increase the delivery of nucleic acids to hepatocytes by about 30%, but requires pre-treatment of saturating agents at high doses to overwhelm Kupffer cell uptake pathways. Such saturating agents, though transient, have poorly understood effects on Kupffer cell biology and are known to affect clearance of other materials like cell-free DNA^33^. Other groups have proposed high-dose pre-administration of glucocorticoids or antibody depletion of Kupffer cells which, while mechanistically informative, lack clinical translatability^34,35^. Finally, a third approach proposed for nanoparticle drug formulations involves co-administration of empty nanoparticles alongside their drug-loaded counterparts at various ratios to increase the accumulation of drug-loaded nanoparticles in non-Kupffer cell populations, including hepatocytes and extrahepatic targets^36,37^. This approach is often colloquially referred to as “cold dosing,” wherein the empty particles contribute no additional toxicity. However, in the case of ionizable lipid nanoparticles, empty lipid nanoparticles do in fact induce significant toxicity at such high doses, as ionizable lipids actively contribute to the immunogenicity and reactogenicity of LNPs^38,39^.

Here, we propose a modified cold dosing paradigm for the case of mRNA-LNPs, termed Decoy Inert Vehicles for Enhanced RNA-LNP Therapeutics (DIVERT), that enables improved efficacy of mRNA-LNPs with minimal additional toxicity over therapeutic mRNA-LNPs alone. As the ionizable lipid component of LNPs simultaneously drives cellular recognition and immune-mediated responses, DIVERT nanoparticles (DIVERT-NPs) are reformulated empty LNPs that maximize the competitiveness towards mRNA-LNPs while minimizing additional toxicities. Specifically, a titration of the active component – ionizable lipid – in empty LNPs enables the identification of a decoy formulation that sufficiently redirects mRNA-LNPs from Kupffer cells to hepatocytes through competition for Kupffer cell phagocytic and endocytic receptors. Critically, we demonstrate that the distribution of a fixed amount of ionizable amongst more particles (i.e., reduced ionizable lipid per nanoparticle) can reduce bulk toxicity. Ultimately, by adsorbing similar serum proteins (i.e., protein corona) as mRNA-LNPs while abrogating endosomal rupture, DIVERT-NPs more closely approximate inert cold dosing. Upon co-administration with mRNA-LNPs, DIVERT-NPs can improve the therapeutic efficacy of mRNA-LNPs without eliciting additional systemic toxicity (**Figure 1**). To maximize competition for Kupffer cell uptake, DIVERT-NPs are co-administered with mRNA-LNPs to simplify dosing complexity and utilize the same lipids, in different proportions, as their mRNA-LNP counterparts. We show that the use of DIVERT-NP co-administration to improve functional delivery of mRNA-LNPs to hepatocytes is generalizable to a wide array of ionizable lipid formulations being utilized by the field. Furthermore, we demonstrate that DIVERT-NP co-administration is effective in two clinically-relevant model systems: secreted protein therapy and hepatic gene editing. We envision that DIVERT-NP can improve the transability of mRNA-LNPs for clinical use by expanding the therapeutic window of liver-directed gene therapies.

**Figure 1.**
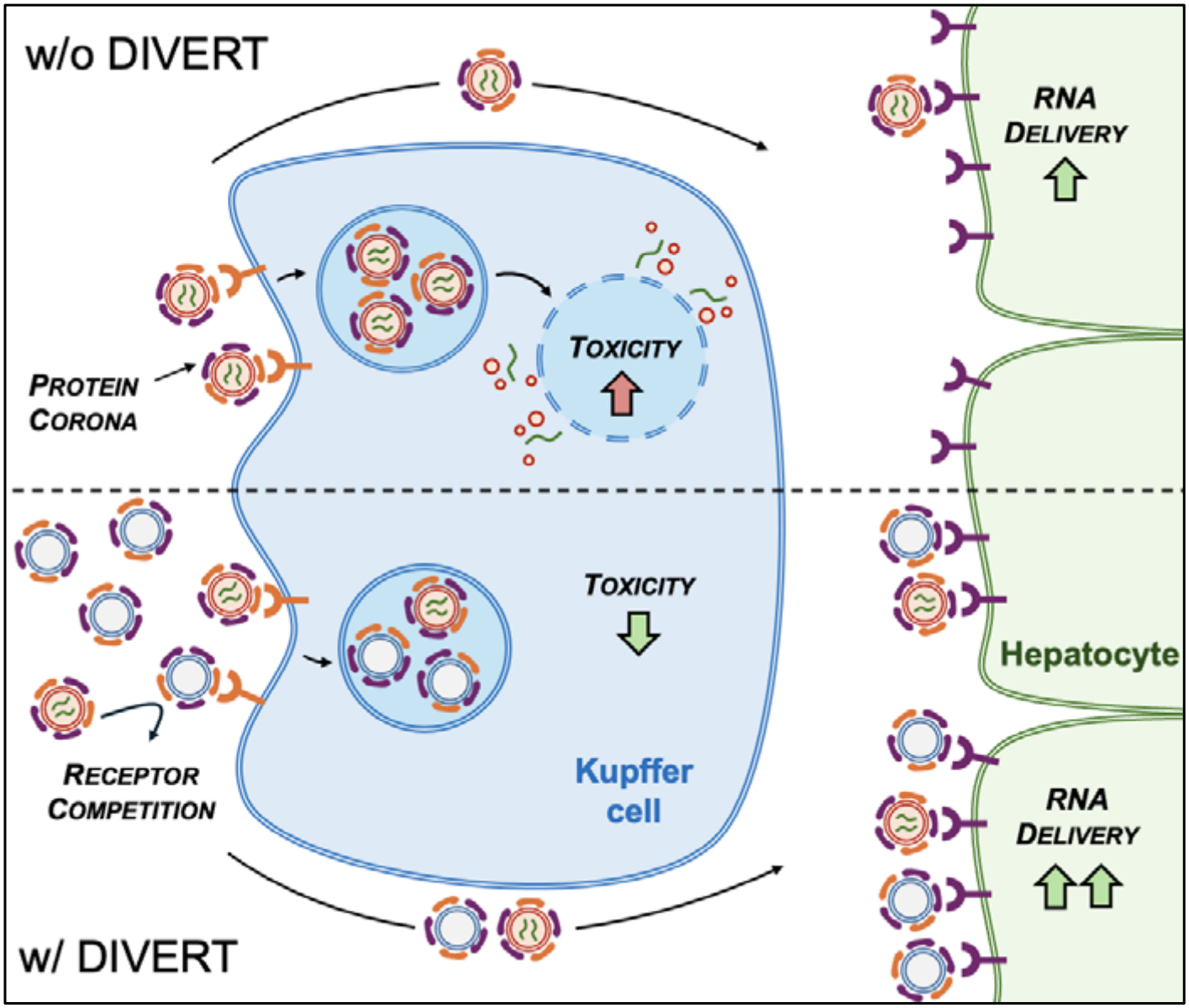
Decoy inert vehicles for enhanced RNA-LNP therapeutics (DIVERT) improves the safety-efficacy profile of RNA-LNP gene therapies. Upon co-administration, DIVERT nanoparticles (DIVERT-NPs; blue circles) actively compete mRNA-LNPs (red circles) for Kupffer cell (KC; blue cells) uptake in the liver. This enables more mRNA-LNPs to reach hepatocytes (green cells) in the liver which have a greater protein production capacity due to their cell state. The DIVERT-NPs adsorb similar protein coronas (orange and purple surface proteins) as their mRNA-LNP counterparts, driving competition for the same cell surface receptors. However, the DIVERT-NPs are designed to have reduced ionizability through the incorporation of less ionizable lipid than their associated mRNA-LNP formulation to reduce the inflammatory response from immune populations like KCs. In other words, despite being taken up by KCs similarly to mRNA-LNPs, DIVERT-NPs do not drive endosomal escape and resulting inflammatory effects. The resulting effect is an improved protein production capacity without additional toxicity at equivalent mRNA doses. DIVERT-NP co-administration provides an alternative dosing axis to simply increasing mRNA-LNP dose to achieve more efficacy, an approach that typically results in increased toxicity.

## Results

### Identification of an optimal decoy formulation

mRNA-LNP formulations have largely been optimized to promote nucleic acid encapsulation and endosomal escape, both of which are unnecessary features of an empty decoy formulation^40^. Therefore, in the development of an optimal empty LNP decoy formulation, we sought to re-optimize the proportion of ionizable lipid in the empty LNPs to minimize immunogenicity while maximizing uptake competition with mRNA-LNPs. We began by screening and characterizing formulations of empty LNPs containing Dlin-MC3-DMA, a clinically-approved gold standard ionizable lipid, starting at the 50% ionizable lipid molar ratio observed in the FDA-approved mRNA-containing LNP down to 0% ionizable lipid (**Figure 2A; Supplemental Figure 1A-D**)^41–43^. In each of these formulations, ionizable lipid was replaced with cholesterol and phospholipid such that the ratio of cholesterol to phospholipid was maintained (**Table 1**). Lipid-anchored PEG was maintained at a fixed molar % to enable protein adsorption and cellular recognition. The empty LNP formulation from this titration that demonstrates optimal competitiveness and minimal toxicity in subsequent assays is later termed the DIVERT-NP for that ionizable lipid.

**Figure 2.**
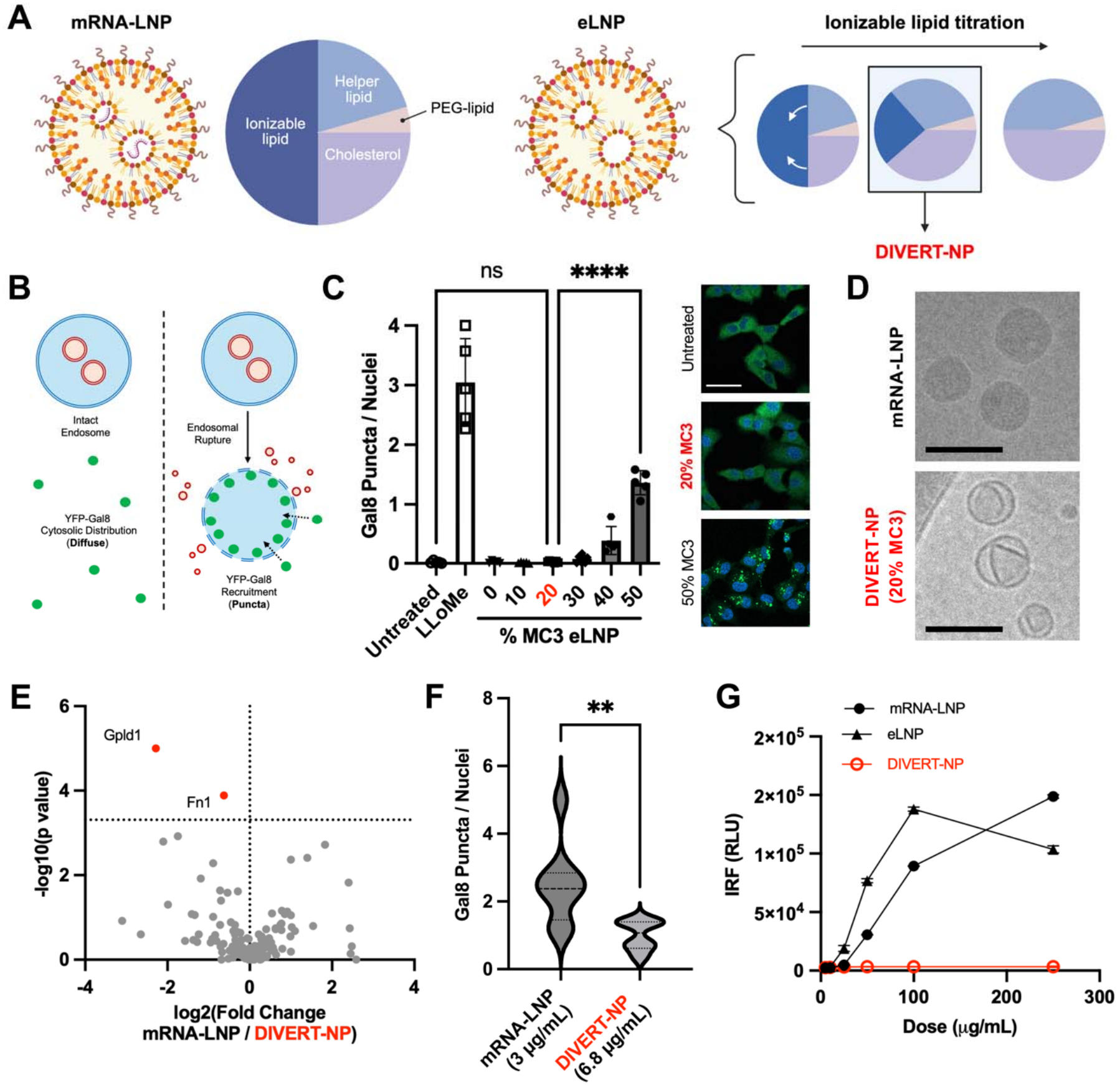
*In vitro* screening identifies an optimal ionizable lipid content for DIVERT-NP that maximizes protein corona adsorption while minimizing toxicity. (A) Schematic of DIVERT-NP identification workflow involving removal of mRNA and a titration of ionizable lipid portion, accompanied by a replacement with phospholipid and cholesterol. (B) Schematic of two outcomes of LNP treatment on Gal8-YFP fusion-containing cells. Cells treated with LNPs that do not induce endosomal rupture (left) retain diffuse cytosolic localization of Gal8-YFP molecules. Cells treated with LNPs that induce endosomal rupture (right) accumulate Gal8-YFP in ruptured endosomes, visible as puncta on microscopy. (C) Quantification of galectin-8 puncta per cell nuclei from confocal microscopy images of Gal8-YFP fusion MDA-MB-231 cells treated with 3µg/mL LNP for 4 hours and stained with Hoechst 33342 before imaging. Representative images of untreated, 20% MC3 eLNP, and 50% MC3 eLNP experimental groups (right; scale bar is 40 microns). One-way ANOVA with multiple comparisons were used to evaluate differences between groups. (D) Cryo-EM images of mRNA-LNP and DIVERT-NP (the selected formulation—20% MC3 eLNP). Scale bar is 100 nanometers. (E) Volcano plot of differential protein corona components of mRNA-LNP and DIVERT-NP. Mann-Whitney test with multiple comparisons correction was performed to determine p-value threshold. (F) Quantification of Gal8 puncta per nuclei of Gal8-YFP fusion MDA-MB-231 cells treated with 3 µg/mL mRNA-LNP or 6.8 µg/mL DIVERT-NP for 4 hours; representative images in Supplemental Figure 2E. Student t-test was used to evaluate differences between treatments. (G) Luminescent readout corresponding to interferon regulatory factor (IRF) production from RAW-Dual™ cells for 16 hours following an 8 hour pulse with increasing concentrations of mRNA-LNP, eLNP, or DIVERT-NP.

**Table 1.**
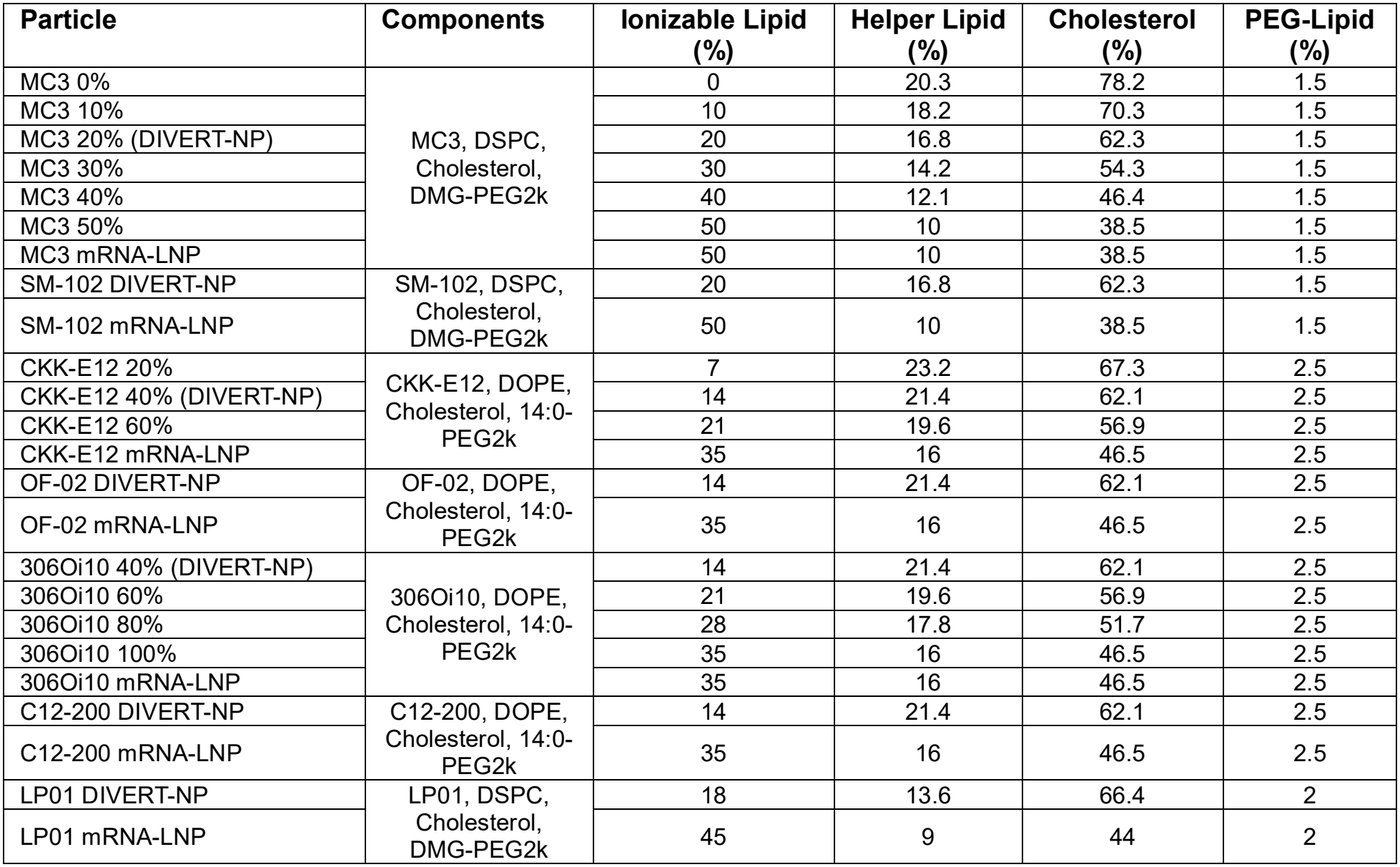
Formulation parameters for decoy lipid nanoparticles.

To evaluate one axis of toxicity, we employed the use of a reporter cell line expressing a fusion Galectin 8 (Gal8) yellow fluorescent protein (YFP). Gal8 is an innate endosomal damage sensor that is typically diffusely present in the cytosol but is rapidly recruited to ruptured endosomes, such as those induced by ionizable lipid nanoparticles (**Figure 2B**). As expected, a titration of ionizable lipid content in empty LNPs revealed that LNPs require a critical mass of ionizable lipid per nanoparticle to drive endosomal escape (**Supplemental Figure 1E**). For MC3, at ionizable lipid molar percentages of 20% and lower, endosomes remained intact unlike with the unmodified parent formulation which induced Gal8 puncta formation (**Figure 2C**). Reduced ionizable lipid content per nanoparticle was further correlated with reduced *in vitro* cytotoxicity in immortalized macrophages (**Supplemental Figure 1F**). Taken together, the results indicate that reduced ionizable lipid presence per LNP decreases direct cytotoxicity at the same total lipid doses.

However, the design criteria for a successful decoy particle necessitate similarity to the mRNA-LNP formulation, which contains 50% MC3 ionizable lipid. mRNA-LNP trafficking is largely governed by the set of serum proteins that adsorb onto the nanoparticle surface upon systemic exposure, termed the protein corona^44^. The ionizable lipid component specifically is known to significantly influence the protein composition of LNP corona^45,46^. Therefore, in the selection of an optimal decoy nanoparticle, we sought to maximize ionizable lipid content amongst formulations that did not induce endosomal escape. Ultimately, for MC3 this was the 20% MC3 formulation which we herein term DIVERT-NP, an empty LNP with 40% as much ionizable as its parent mRNA-LNP.

### Characterization of DIVERT-NPs

We then further characterized DIVERT-NPs on structural, biophysical, and functional bases as compared to mRNA-LNPs. Structural analysis via cryo-electron microscopy revealed polymorphic structures with aqueous and lipid-dense pockets, as evidenced by electron dense regions (**Figure 2D**). These observations are likely explained by the low ionizable lipid content, increased proportion of cholesterol and phospholipid, and the absence of mRNA in DIVERT-NP. Owing to the lack of mRNA, DIVERT-NPs had a smaller size distribution as compared to mRNA-LNPs via dynamic light scattering (**Supplemental Figure 2A**). Furthermore, DIVERT-NPs showed considerable stability at 4°C, maintaining polydispersity under 0.3 and showing no significant changes in diameter (**Supplemental Figure 2B**).

As we hypothesized that the protein corona of DIVERT-NP would influence its ability to compete with mRNA-LNPs for Kupffer cell uptake, we decided to compare the protein corona composition of these two formulations. Interestingly, the relative proportion of most proteins, including apolipoproteins, within each formulation’s corona did not differ significantly with the exception of two proteins that were enriched on DIVERT-NP surface: glycosylphosphatidylinositol-specific phospholipase D1 (Gpld1) and fibronectin (Fn1) (**Figure 2E**). Gpld1 is responsible for cleavage of inositol phosphate linkages in GPI-anchored proteins and is associated with high-density lipoproteins in circulation. We suspect that the increased recruitment of this protein to DIVERT-NP relative to mRNA-LNP is due to the increased proportion of phospholipid in the particle. The role of increased fibronectin presence within the protein corona of DIVERT-NP, however, is unclear. All other proteins found in the coronas were found at similar proportions in both formulations, suggesting similarity in particle characteristics and corona-mediated uptake.

Next, we performed a series of functional assays to confirm that DIVERT-NP had reduced capacity for inducing endosomal escape but could still successfully compete mRNA-LNPs. First, incubation of DIVERT-NP and mRNA-LNP with a charge-sensitive fluorescent dye, 6-(p-toluidino)-2-naphthalenesulfonic acid (TNS), demonstrated that under increasingly acidic pHs mimicking endosomal trafficking, mRNA-LNPs, but not DIVERT-NPs, produced a significant positive charge (**Supplemental Figure 2C**). The expected biological consequence of reduced ionizability at endosomal pH would be reduced endosomal rupture. We observed that at the same total lipid doses, DIVERT-NP induced little to no rupture of endosomes, while mRNA-LNPs produced many Gal8 puncta (**Supplemental Figure 2D**). We then tested the effect of dosing DIVERT-NP and mRNA-LNP at the same *ionizable lipid* dose, as opposed to total lipid as before. In effect, we sought to evaluate if spreading a fixed amount of ionizable lipid amongst more nanoparticles (i.e., DIVERT-NP) would reduce endosomal rupture. Interestingly, mRNA-LNP dosed at 3 μg/mL generated more ruptured endosomes than DIVERT-NP dosed at 6.8 μg/mL (more total lipid, but equivalent ionizable lipid content) (**Figure 2F; Supplemental Figure 2E**). While our parameter for optimization was the rupture of endosomes, we wanted to further assess if a reduction in endosomal rupture resulted in a reduced inflammatory response in macrophages. As such, we measured the production of interferon regulatory factors (IRF) in RAW-Dual™ and found that while empty LNPs with no formulation changes (i.e., 50% MC3) and mRNA-LNP induced dose-dependent production of IRF, DIVERT-NP-treated cells had no such response (**Figure 2G**). Finally, we observed that when co-administered to macrophages *in vitro*, DIVERT-NP reduced uptake of mRNA-LNPs in a dose dependent manner, confirming that DIVERT-NP retained competitive capacity (**Supplemental Figure 2F**).

### DIVERT-NP are less inflammatory and hepatotoxic than mRNA-LNP *in vivo*

With these *in vitro* results and characterizations of DIVERT-NP, we moved to *in vivo* systems to assess *in vivo* toxicity and efficacy. First, we utilized a model of pre-existing inflammation involving lipopolysaccharide (LPS) pre-treatment to assess the stimulation of Kupffer cells and subsequent hepatic crosstalk. DIVERT-NP (20 mol% MC3) was dosed at 15, 37.5, and 75 mg lipid/kg body weight (m/k), and unmodified empty LNP containing 50 mol% MC3 (eLNP) was dosed at 7.5 and 15 mg lipid/kg body weight (**Figure 3A**). eLNP induced a significantly stronger inflammatory cytokine response, as measured by plasma TNF-α, than DIVERT-NP at equivalent lipid doses (**Figure 3B**). The highest dose of DIVERT-NP had 5 times more lipid than the highest eLNP dose, and yet eLNP at that dose continued to induce a stronger inflammatory cytokine response. This is particularly notable given that 75 m/k DIVERT-NP constitutes more total ionizable lipid than 15 m/k eLNP. This trend of DIVERT-NP having lower inflammatory response holds even after scaling for the differences in the amount ionizable lipid in DIVERT-NP and eLNP (**Supplemental Figure 3A**). At the same ionizable lipid dose of 7.5 mg MC3 / kg, eLNP generated more than double the inflammatory response as DIVERT-NP. Therefore, the distribution of ionizable lipid amongst more LNPs reduces the inflammatory response to ionizable lipid presence, confirming our *in vitro* observations. Hepatic crosstalk (i.e., Kupffer cell inflammation leading to hepatocyte stress and cell death) can be evaluated via the secretion of aspartate aminotransferase (AST) and alanine aminotransferase (ALT). eLNP induced elevations in AST and ALT at low doses, while DIVERT-NP induced such secretion only at the highest dose (**Figure 3C; Supplemental Figure 3B**).

**Figure 3.**
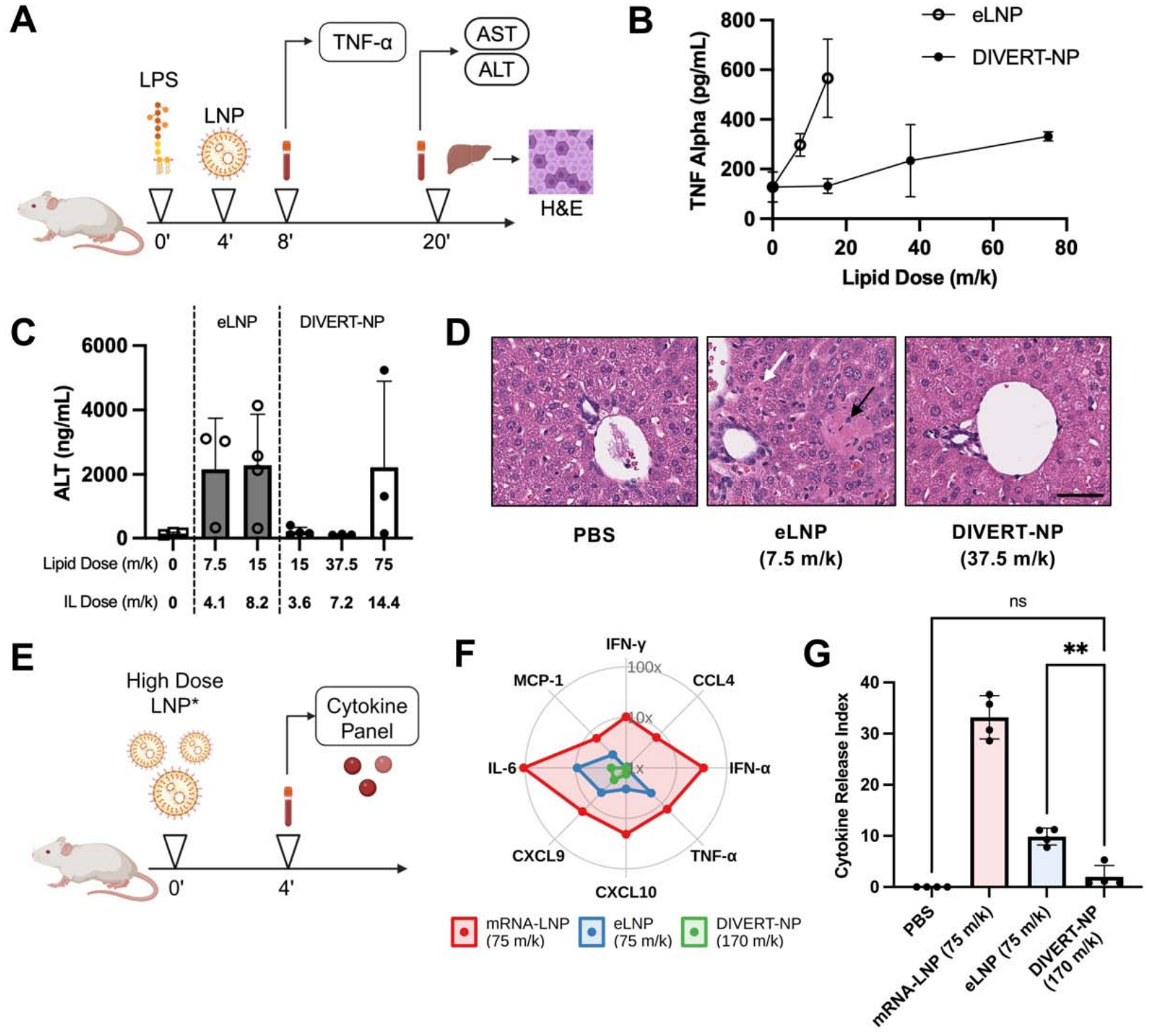
DIVERT-NP has a significantly muted inflammatory profile *in vivo* compared to unmodified empty LNP (eLNP) formulations. (A) Schematic of pre-existing inflammation model with LPS pre-treatment, LNP dosing, blood draws, organ excision and corresponding analyte readouts for each timepoint (n = 3-4 mice per condition). (B) TNF-levels in plasma 4 hours after LNP administration. (C) Plasma ALT levels 16 hours after LNP administration. Total lipid dose and corresponding ionizable lipid (IL) dose indicated below the horizontal axis. (D) Representative hematoxylin and eosin staining of liver sections from euthanized mice in 3 different treatment groups. Scale bar is 50 microns. White arrow and black arrow indicate areas of neutrophil infiltration and necrotic foci, respectively. (E) Schematic of healthy mouse high dose LNP model for assessing cytokine release syndrome. *Formulations were dosed at equivalent ionizable lipid doses. mRNA-LNP and eLNP were dosed at 75 mg total lipid / kg body weight while DIVERT-NP was dosed at 170 mg total lipid / kg. (F) Cytokine radar plot 4 hours after LNP administration. Cytokine values are reported as fold change above limit of detection. (G) Log₂-sum index of cytokine fold changes for each formulation.

These hepatic insults can be visualized on H&E staining of liver sections following this treatment course. Representative images of livers show that DIVERT-NP at 37.5 m/k (containing 7.5 mg MC3 / kg) have moderate hydropic degeneration of some periportal hepatocytes, but notably no cellular necrosis or neutrophilic invasion (**Figure 3D**). At the lowest dose of eLNP, 7.5 m/k (containing 3.75 mg MC3 / kg), however, we observed mild acute hepatocellular degeneration and necrosis with necrotic foci (black arrow) and infiltration of neutrophils (white arrow). These findings explain the observation of AST/ALT elevation in the eLNP groups. Once again, the 37.5 m/k dose of DIVERT-NP contains more than double the total ionizable lipid of the 7.5 m/k eLNP dose, demonstrating that ionizable lipid load per particle is a driver of inflammation and downstream hepatotoxicity.

To further assess the *in vivo* toxicity of DIVERT-NP, we assessed cytokine response in healthy, unperturbed (i.e., no LPS pre-treatment) mice (**Figure 3E**). Specifically, we dosed mRNA-LNP and eLNP at 75 mg lipid / kg and dosed DIVERT-NP at 170 mg lipid / kg. All 3 of these doses, despite the larger total lipid mass in the DIVERT-NP condition, correspond to the same dose of ionizable lipid (MC3): 41 mg MC3 / kg. Four hours after administration of LNPs, serum cytokine levels were assessed. As expected, mRNA-LNP produced the most robust cytokine response, largely owing to the presence of single stranded mRNA (**Figure 3F**). This is particularly evident when comparing mRNA-LNP (red) to eLNP (blue) which differ only in the presence or absence of cargo, respectively. While both produce cytokines consistent with an acute phase inflammatory response (TNF-α, IL-6, MCP-1), mRNA-LNP further elicits production of interferons (IFN-α, IFN-γ) consistent with viral infection. As such, it is once again clear that eLNP is itself cytotoxic and inflammatory, further emphasizing the need for DIVERT.

As expected, DIVERT-NP, even at a greater than 2-fold increase in lipid dose, generated a significantly muted overall cytokine profile, as measured by cytokine release index, compared to eLNP or mRNA-LNP (**Figure 3G**). When comparing to eLNP, DIVERT-NP generated less acute phase inflammatory signals such as TNF-α, IL-6, and MCP-1 suggesting a favorable safety profile. Given that all conditions contained the same total dose of ionizable lipid, we attribute the reduced cytokine production and muted inflammatory response to the inability of DIVERT-NP to rupture endosomes.

### DIVERT-NP enhances hepatic translation of mRNA

With the minimal toxicity profile of DIVERT-NP based on clinical biomarkers, histology, and serum cytokine analysis, we explored the *in vivo* capacity for DIVERT-NP to compete with mRNA-LNPs for KC uptake in mice. We began by co-administering luciferase-encoding mRNA-LNP with DIVERT-NP at either a 2:1 or 5:1 mass ratio. 6 hours after administration, organs were excised and imaged to assess the amount of protein production. DIVERT-NP at 2:1 and 5:1 ratios resulted in increases in liver luminescent flux of 78% and 137%, respectively (**Figure 4A**). Interestingly, while the spleen did not significantly change protein expression, lung protein expression increased by 63% and 200% at 2:1 and 5:1 DIVERT-NP co-administration, respectively. We attribute this increase in accumulation of LNPs and subsequent protein expression in the lungs to a competitive blockade of the mononuclear phagocytes of the liver and spleen.

**Figure 4.**
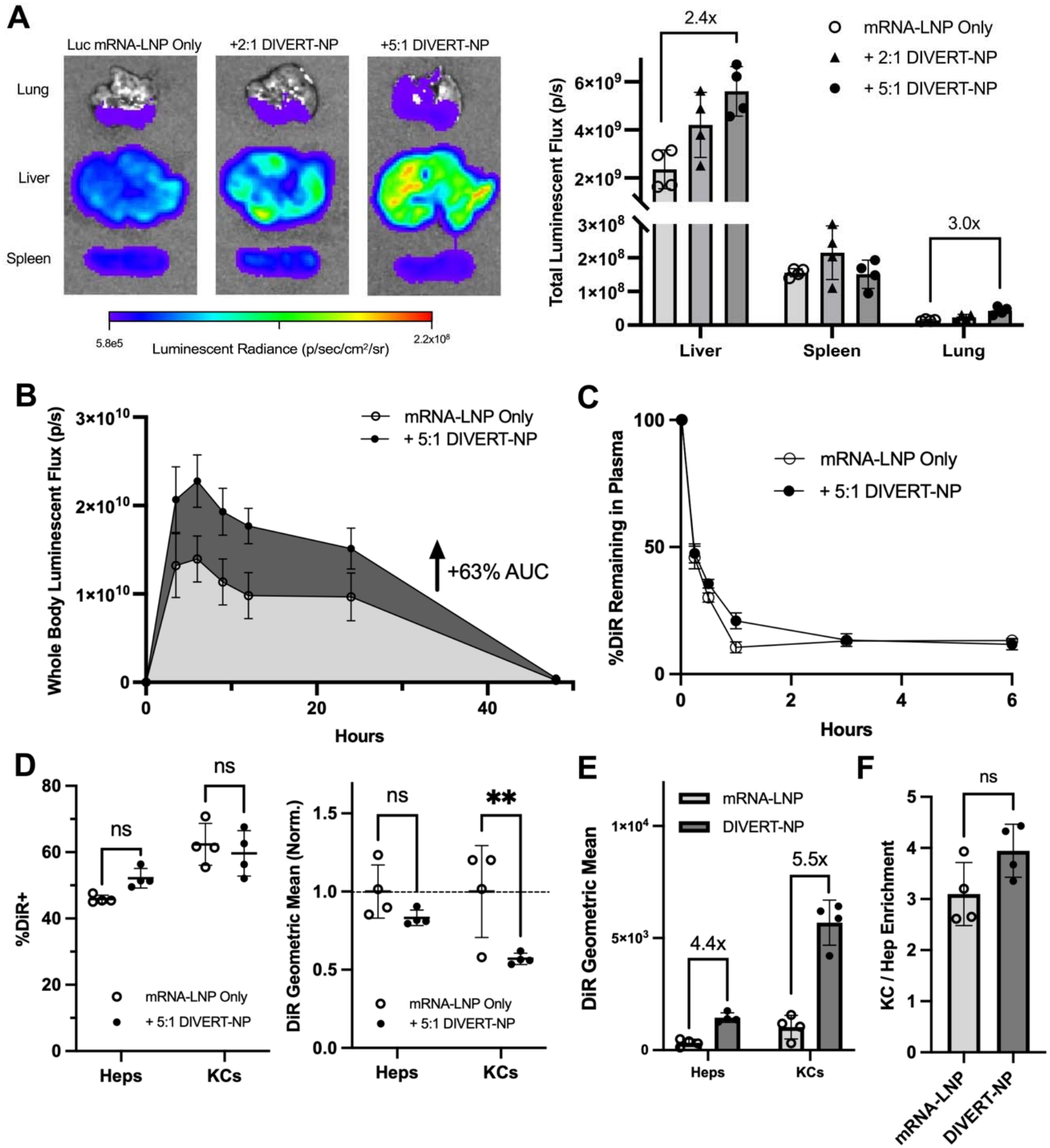
DIVERT-NP co-administration improves hepatic mRNA translation into protein at fixed mRNA-LNP doses. (A) Representative IVIS bioluminescence images (left) and quantified luminescent flux (right) from livers, lungs, and spleens excised 6 hours after mice were treated with 0.3 mg/kg luciferase-encoding mRNA-LNP with or without 2:1 or 5:1 DIVERT-NP:mRNA-LNP co-administration; n = 4 mice per treatment group. (B) Pharmacokinetic profile of whole mouse luminescent flux over 48 hours following 0.3 mg/kg luciferase-encoding mRNA-LNP with and without 5:1 DIVERT-NP:mRNA-LNP dosing (n = 4 mice per condition). (C) Plasma DiR signal at various time points following administration of DiR-labeled mRNA-LNP with or without 5:1 DIVERT-NP (n = 5 mice per treatment group). (D) Single cell flow cytometry statistics, %DiR+ cells and normalized geometric mean of positive populations, of live hepatocytes (ASGPR+) and live Kupffer cells (F4/80+) one hour after administration of DiR-labeled mRNA-LNP with or without unlabeled DIVERT-NP. Statistical tests are two-way ANOVAs; 3-4 mice per condition. (E) Single cell accumulation of DiR-labeled mRNA-LNP (light grey) or DiR-labeled DIVERT-NP (dark grey) in hepatocytes and Kupffer cells following administration of 5:1 DIVERT-NP:mRNA-LNP. Relative accumulations of each particle type in hepatocytes and Kupffer cells are displayed above bars. (F) Fold change in accumulation of mRNA-LNP of DIVERT-NP in Kupffer cells over hepatocytes.

To investigate whether the inclusion of DIVERT-NP in a dose altered the pharmacokinetic profile of protein translation, we repeated this experiment at 5:1 DIVERT-NP co-administration with luciferase-encoding mRNA-LNP and measured whole body luminescent flux over 48 hours. Over the course of 48 hours, we observed that DIVERT-NP does not shift the pharmacokinetic profile with respect to protein expression half-life but instead elevates expression at each timepoint, resulting in a 63% increase in area under the curve (**Figure 4B**). This is consistent with our expectation that DIVERT-NPs actively compete mRNA-LNPs from Kupffer cells and enables mRNA-LNPs to better partition to hepatocytes, which are more efficient at translating exogenous mRNA. To assess if this redistribution was the result of mRNA-LNP half-life extension, we dye-labeled mRNA-LNPs and co-administered them with unlabeled DIVERT-NP. Using microfluidic resistive pulse sensing coupled with fluorescence microscopy, we first confirmed that upon co-incubation mRNA-LNP and DIVERT-NP did not undergo lipid mixing (**Supplemental Figure 4**). Following this confirmation, pharmacokinetic analysis in the blood revealed that upon co-administration with unlabeled DIVERT-NP, circulating levels of mRNA-LNP were only slightly elevated relative to when mRNA-LNP is dosed alone (**Figure 4C**). The lack of a significant half-life extension supports the hypothesis of a transient competitive state between DIVERT-NP and mRNA-LNP followed by a rapid redistribution of mRNA-LNP away from Kupffer cells and splenic macrophages to hepatocytes and extrahepatic tissues, hence increasing liver and lung protein expression, respectively.

To further evaluate this hypothesis, we investigated if mRNA-LNP was being redistributed intrahepatically in the presence of DIVERT-NP. Single-cell analysis of the liver one hour after administration of DiR-labeled mRNA-LNP with or without unlabeled DIVERT-NP revealed a slight upwards trend, but no significant difference in the percentage of hepatocytes (ASGPR+) internalizing mRNA-LNP in the presence of DIVERT-NP (**Figure 4D; Supplemental Figure 5**). Interestingly, the geometric mean of DiR signal within these two populations shows that there is a degree of competition in both hepatocytes and Kupffer cells (F4/80+) at the 5:1 dosing regimen. The dominant effect is seen in the Kupffer cells, where DIVERT-NP co-administration enabled a nearly 43% reduction in mRNA-LNPs taken up by Kupffer cells.

As DIVERT-NP and mRNA-LNP differed structurally and had some protein corona differences, we assessed their relative uptake in the 5:1 DIVERT-NP:mRNA-LNP condition by dye labeling either DIVERT-NP or mRNA-LNP in separate conditions. We found that DIVERT-NP was taken up by Kupffer cells and hepatocytes in a near-quantitative manner relative to mRNA-LNP. Specifically, when dosed at a 5:1 ratio with mRNA-LNP, DIVERT-NP was taken up by hepatocytes at a 4.4-fold ratio to mRNA-LNP and by Kupffer cells at a 5.5-fold ratio (**Figure 4E**). While this suggests a slight enrichment of DIVERT-NP uptake in Kupffer cells, there was no significant difference in the ratio of uptake between mRNA-LNP and DIVERT-NP (**Figure 4F**). Taken together, the presence of DIVERT-NP as a co-administered decoy particle enables effective, near-quantitative evasion of the mononuclear phagocytosis system and greater accumulation of mRNA-LNP at hepatocytes.

### DIVERT generalizes to multiple ionizable lipid formulations

Though currently the clinical gold standard, Dlin-DMA-MC3 is largely considered a first-generation ionizable lipid. To evaluate if DIVERT-NP is a generalizable approach, we assessed a series of chemically and functionally diverse ionizable lipids from literature and the clinic: SM-102, CKK-E12, OF-02, 306Oi10, C12-200, and LP-01^24,26,27,47–49^. First, we synthesized mRNA-LNPs of each ionizable lipid at formulation ratios defined by the literature and DIVERT-NPs with 40% of the ionizable lipid (IL) content as their parent formulation (i.e., if mRNA-LNP contains 50% IL, DIVERT-NP contains 20%; if mRNA-LNP contains 35% IL, DIVERT-NP contains 14%) (**Table 1**). In all cases, the reduced ionizable lipid fraction was replaced with helper lipid (DSPC or DOPE) and cholesterol while maintaining the level of PEG-lipid of the parent formulation. Upon treatment of Gal8-YFP MDA-MB-231 cells, DIVERT-NP versions of all assessed ionizable lipids reduced endosomal rupture as measured by Gal8 puncta formation (**Supplemental Figure 6A**). As with MC3, we assessed the effect of 5:1 DIVERT-NP:mRNA-LNP co-administration *in vivo* with luciferase-encoding mRNA-LNP for each ionizable lipid. The fold change in total luminescent flux between DIVERT-NP co-administration of luciferase-encoding mRNA-LNP alone is shown (**Figure 5A, left**). CKK-E12 performed the best in this assay, with a 2-fold improvement in luminescent flux. OF-02, SM-102, and LP-01 demonstrated a modest improvement in expression of ∼50%. In contrast, C12-200 and 306Oi10 demonstrated no measurable improvement from co-administration with DIVERT-NP.

**Figure 5.**
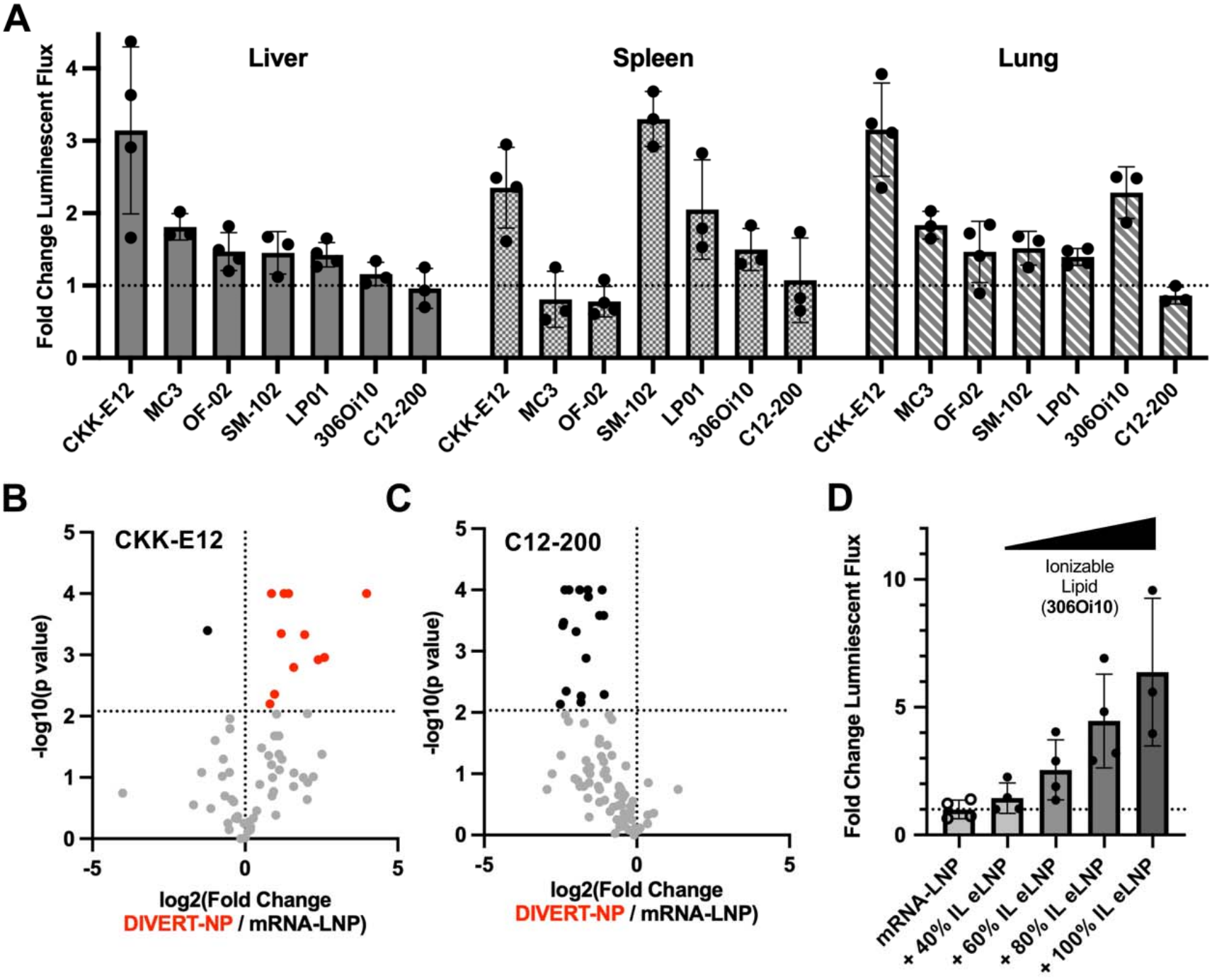
DIVERT-NP generalizes to multiple classes of ionizable lipids. (A) Fold change in luminescent flux of livers (left), spleens (middle), and lung (right) from mice 6 hours after treatment with 0.3 mg/kg mRNA-LNP alone or 5:1 DIVERT-NP:mRNA-LNP for each ionizable lipid. Fold changes above 1 represent increases in protein production from DIVERT-NP co-administration (n = 3-4 per treatment group). (B-C) Volcano plot of differential protein corona components of mRNA-LNP and DIVERT-NP for (B) CKK-E12, the top performing ionizable lipid from (A), and (C) C12-200, the worst performing ionizable lipid from (A). Mann-Whitney test with multiple comparisons correction was performed to determine p-value threshold. (D) Whole body luminescent flux of mice treated with 0.3 mg/kg 306Oi10 mRNA-LNP alone or with 5:1 of empty LNPs of increasing ionizable lipid content.

For each lipid, we also investigated the effects of DIVERT co-administration on protein production in the spleen, the other major mononuclear phagocyte organ, and the lungs, a representative extrahepatic organ. In the spleen, outcomes were mixed (**Figure 5A, middle**). 4 of the 7 formulations demonstrated improved protein expression while MC3, OF-02, and C12-200 demonstrated no measurable changes or reductions in splenic protein expression. Although the spleen is a macrophage-rich tissue, we attribute these non-uniform effects to variability in each ionizable lipid DIVERT formulation’s ability to compete for splenic macrophage uptake. As seen with MC3, low doses of decoy resulted in increases in splenic expression while higher doses of decoy saw reductions in splenic expression. Therefore, depending on the extent of competition derived from the decoy formulation, the spleen may experience increases or decreases in expression.

In the lung, however, all formulations but C12-200 experienced increases in protein expression (**Figure 5A, right**). Furthermore, except for 306Oi10, all ionizable lipids demonstrated correlation between the fold change improvements in lung luminescent flux due to DIVERT as liver luminescent flux fold changes (**Supplemental Figure 6B**). For example, CKK-E12 produced the greatest improvements in both lung and liver luminescent flux and C12-200 failed to produce effects in either organ. Such observations in the lung are consistent with our expectations that DIVERT would cause phagocytic competition in macrophage-rich organs like the liver and spleen while enabling increased redistribution to hepatic parenchyma and tissues like the lung.

When assessing factors that may have affected DIVERT performance in the liver, we found no obvious trends across phospholipid or PEG-lipid choice, starting or final ionizable lipid content, lipid branching, tail length, or core structure. As such, we turned to biophysical properties to identify features that may predict DIVERT efficacy. Specifically, we took CKK-E12, our top performing lipid, and C12-200, the worst performing lipid, and compared the protein corona of the mRNA-LNP and DIVERT-NP formulations. We found that CKK-E12 DIVERT-NP successfully enriched 11 proteins on its surface relative to the CKK-E12 mRNA-LNP (**Figure 5B**, **Table 2**). Alpha-2-HS-glycoprotein, or fetuin-A, was highly enriched, over 15-fold, on the surface of CKK-E12 DIVERT relative to CKK-E12 mRNA-LNP. It has been reported that fetuin-A serves as an opsonin for Kupffer cell-mediated clearance of fatty acids and can serve as a ligand for TLR4, a known receptor in the recognition and clearance of mRNA-LNPs. This, along with the myriad of other serum opsonins (complement C-4, mannose binding protein, serum amyloid A-4) and apolipoproteins (ApoB-100 and ApoA-IV) enriched on the CKK-E12 DIVERT surface suggest that the recruitment of opsonins and apolipoproteins on the surface of DIVERT may facilitate effective competition. In stark contrast, the protein corona of C12-200 DIVERT-NP was depleted in 17 proteins compared to that of C12-200 mRNA-LNP (**Figure 5C**, **Table 3**). Specifically, C12-200 DIVERT’s protein corona is depleted in key opsonins (fibrinogen, complement, mannose-binding protein) and apolipoproteins (ApoB-100 and ApoA-IV), further suggesting the importance of these proteins to Kupffer cell competition. Taken together, this affirms our hypothesis that to successfully compete with mRNA-LNP, DIVERT-NP needs to recruit a similar (in the case of MC3; **Figure 2E**) or enriched (as with CKK-E12) protein corona compared to mRNA-LNP. Furthermore, comparative protein corona analysis may serve as a guide to predict *in vivo* efficacy of DIVERT-NP.

**Table 2.** Proteins enriched in corona of CKK-E12 DIVERT relative to CKK-E12 mRNA-LNP.

| **Protein** | **Fold Change Enrichment** | **P-Value** |
|---|---|---|
| Alpha-2-HS-glycoprotein | 15.8 | <0.0001 |
| Inter-alpha-trypsin inhibitor heavy chain H1 | 6.1 | 0.0011 |
| Mannose-binding protein C | 5.2 | 0.0012 |
| Serum amyloid A-4 protein | 3.9 | 0.00047 |
| Gelsolin | 3.0 | 0.0016 |
| Murinoglobulin-1 | 2.7 | <0.0001 |
| Gpld1 | 2.4 | <0.0001 |
| ApoA-IV | 2.3 | 0.00045 |
| Albumin | 1.9 | 0.0044 |
| ApoB-100 | 1.8 | <0.0001 |
| Complement C4-B | 1.8 | 0.0063 |

**Table 3.** Proteins enriched in corona of C12-200 mRNA-LNP relative to C12-200 DIVERT-NP.

| **Protein** | **Fold Change Enrichment** | **P-Value** |
|---|---|---|
| Vitronectin | 5.7 | 0.0073 |
| Fibrinogen alpha chain | 5.4 | 0.00038 |
| Fibrinogen beta chain | 5.3 | 0.00034 |
| Lumican | 5.1 | <0.0001 |
| Complement C1s-1 subcomponent | 5.0 | 0.00450001 |
| Phosphatidylinositol-glycan-specific phospholipase D | 4.7 | <0.0001 |
| Serum paraoxonase/arylesterase 1 | 4.0 | 0.00048 |
| Clusterin | 3.7 | <0.0001 |
| Fibrinogen gamma chain | 3.6 | 0.0068 |
| Mannose-binding protein C | 3.5 | 0.0054 |
| Apolipoprotein E | 3.2 | 0.0013 |
| Serine protease inhibitor A3K | 3.0 | <0.0001 |
| Apolipoprotein A-IV | 3.0 | 0.00013 |
| Prelamin-A/C | 2.3 | 0.00026 |
| Apolipoprotein B-100 | 2.2 | <0.0001 |
| Murinoglobulin-1 | 2.1 | 0.00026 |
| Annexin A2 | 2.1 | 0.0051 |

### DIVERT can be reoptimized for each ionizable lipid

As DIVERT-NP was optimized for MC3, the variability in efficacy seen with DIVERT for other ionizable lipids in different organs is likely driven by the unique chemical and biophysical properties of each ionizable lipid. In other words, a titration of C12-200 to 14% (40% of starting ionizable lipid) was insufficient to recruit a competitive protein corona while a titration of CKK-E12 to 14% (once again, 40% of the starting ionizable lipid) recruited a highly competitive protein corona. Therefore, we hypothesize that each ionizable lipid requires a degree of optimization of its corresponding decoy particle, particularly the proportion of ionizable lipid in the decoy relative to the mRNA-loaded base formulation. In particular, we hypothesized that increasing amounts of ionizable lipid in the decoy will enrich the resulting protein corona for competition with mRNA-LNPs. To test this, we titrated the level of ionizable lipid in the decoy particle for 306Oi10, one of the non-responders, while maintaining the amount of mRNA-LNP and the ratio of decoy to loaded particle. Beginning at the 40% level specified by DIVERT, decoy ionizable lipid content was titrated up to 60%, 80%, and 100% ionizable lipid content relative to the parent mRNA-LNP formulation (**Table 1**). As with DIVERT-NP, 60% and 80% ionizable lipid content had reduced endosomal rupture in a Gal8 assay relative to mRNA-LNP (**Supplemental Figure 6C**). When dosed with 306Oi10 mRNA-LNP at 5:1 ratios in mice, these two decoy formulations improved luminescent signal (i.e., protein production) by 154% and 349%, respectively (**Figure 5D**; **Table 1**). As the proportion of ionizable lipid in the decoy formulation approached that of the mRNA-LNP formulation, the competitive effect, as measured by increased protein expression, increased. We further demonstrated that a similar re-optimization could be performed for C12-200, another apparent non-performer, to rescue DIVERT efficacy (**Supplemental Figure 6D**). Therefore, for each ionizable lipid formulation, we propose that there exists a decoy formulation that maximizes an improvement in efficacy of the mRNA-LNP while minimizing additional toxicity from decoy particles.

### DIVERT enhances protein replacement therapy

To evaluate DIVERT’s effectiveness in improving protein replacement therapies, we selected CKK-E12 and its corresponding DIVERT-NP as CKK-E12 demonstrated the greatest improvement in protein production when dosed with its DIVERT-NP formulation. As with 306Oi10 and MC3, we found that decoy ionizable lipid content for CKK-E12 correlates positively with endosomal escape and competitive capacity (**Table 1; Supplemental Figure 6E-F**). We selected a model system of human erythropoietin (hEPO) protein replacement therapy wherein hEPO mRNA, delivered by LNPs, is translated in hepatocytes for secretion into the blood where it is biologically active. Here, we specifically tested the effects of CKK-E12 DIVERT-NP co-administration on the efficacy of CKK-E12 hEPO mRNA-LNPs. With 5:1 co-administration and a fixed amount of CKK-E12 mRNA-LNP, we observed a 2-fold increase in secreted protein production at 6 hours post-administration (**Figure 6A**).

**Figure 6.**
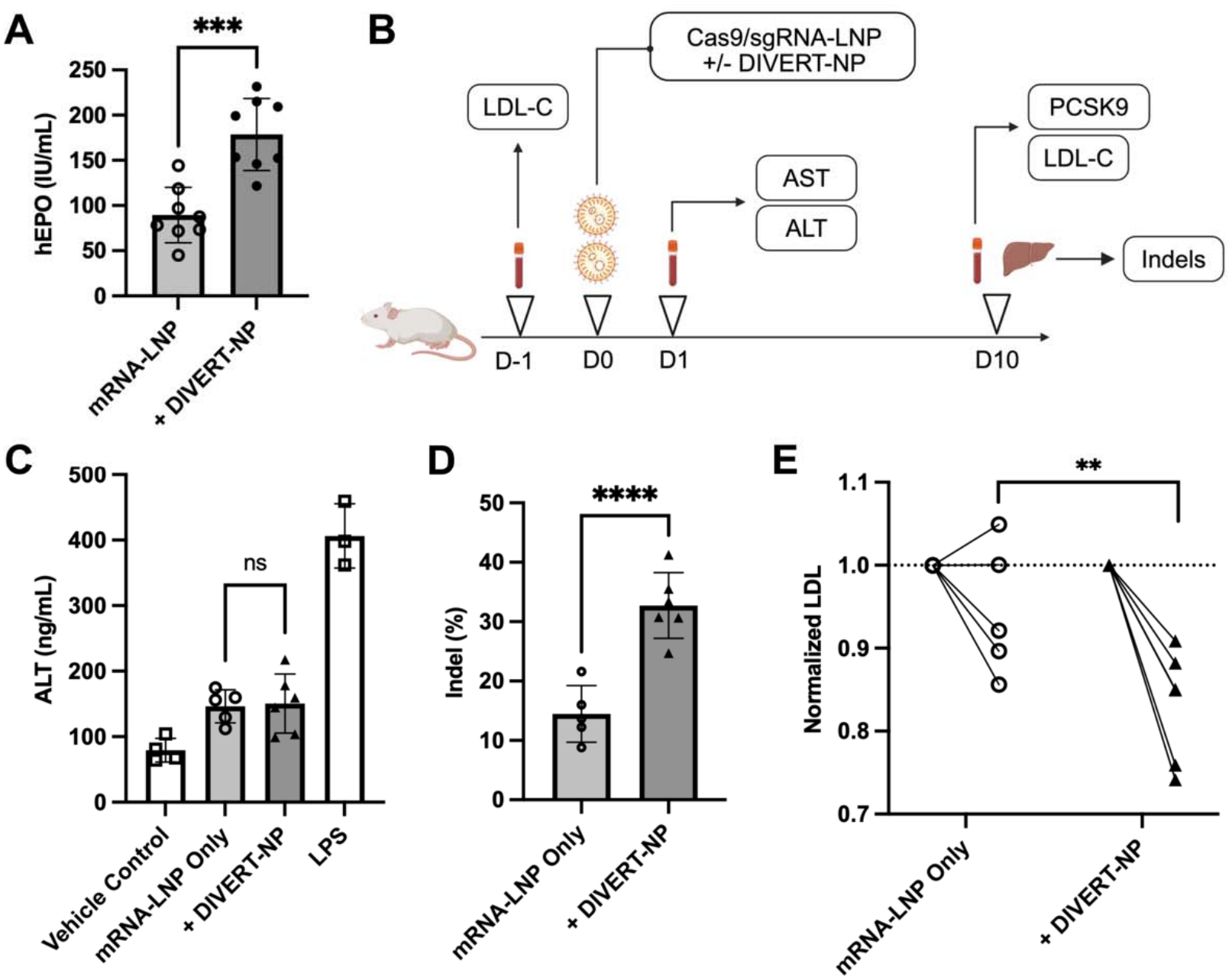
DIVERT-NP co-administration improves efficacy of liver-directed gene therapies without additional toxicity. (A) Plasma human erythropoietin (hEPO) levels in mice 6 hours after treatment with 0.3 mg/kg hEPO-encoding mRNA-LNP with or without 5:1 DIVERT-NP:mRNA-LNP (CKK-E12 DIVERT-NP has 40% ionizable lipid relative to CKK-E12 mRNA-LNP formulation). Statistical comparisons are from a student t-test; 8 mice per condition. (B) Experimental timeline of *Pcsk9* gene editing model with blood draws at various timepoints, administration of LNPs, and readouts for plasma analytes and hepatocyte gene editing. (C) Plasma ALT levels in mice 24 hours after treatment with Cas9/sgRNA-LNP (mRNA-LNP) with or without 2:1 DIVERT-NP:mRNA-LNP. Comparisons shown are from a one-way ANOVA with multiple comparisons to the mRNA-LNP only condition; n = 5-6 mice per experimental condition and 3 mice for LPS control. (D) Liver insertion deletion percentage at the murine *Pcsk9* locus and (E) changes in LDL-C from baseline at 10 days post-treatment with Cas9/sgRNA-LNP (mRNA-LNP) with or without various levels of DIVERT-NP co-administration.

### DIVERT enhances gene editing without additional toxicity

We then evaluated the DIVERT-NP co-administration approach in the context of a therapeutic *Pcsk9* gene editing model. The generation of insertions and deletions in the *Pcsk9* locus in hepatocytes and subsequent reduction of secreted serum PCSK9 results in reduced low-density lipoprotein cholesterol (LDL-C) levels, a significant driver of cardiovascular disease. As discussed previously, clinical programs evaluating liver-directed gene editing have observed liver-associated toxicities at therapeutically efficacious doses^23^. Therefore, we sought to evaluate if DIVERT-NP co-administration could boost the efficacy of gene editing therapies without additional toxicity to widen the therapeutic window.

We co-encapsulated Cas9 mRNA and sgRNA against the murine *Pcsk9* locus into CKK-E12 mRNA-LNPs and then administered fixed amounts of mRNA-LNP with or without CKK-E12 DIVERT-NPs at a 2:1 ratio (**Figure 6B**). To assess LNP-mediated toxicity, we measured levels of serum transaminases 24 hours following dosing. As previously reported, CKK-E12 mRNA-LNP demonstrates slight elevations in ALT and AST above PBS-treated mice^50^. However, 2:1 DIVERT-NP:mRNA-LNP dosing did not produce any additional toxicity, as measured by serum ALT, indicating a minimal toxicity profile for DIVERT-NP co-administration (**Figure 6C; Supplemental Figure 7A**).

To assess efficacy, we quantified insertions and deletions, serum PCSK9 levels, and LDL-C 10 days after administration. Cas9/sgRNA-LNPs alone generated 14% indels at a dose of 0.5 mg mRNA/kg, while both 2:1 and 5:1 DIVERT-NP:mRNA-LNP achieved greater than 30% indels at the same mRNA dosage (**Figure 6D; Supplemental Figure 7B**). Consistent with the indel results, serum PCSK9 levels were reduced relative to untreated controls in all 3 treatment groups (**Supplemental Figure 7C**). When observing the biological outcome of reduced serum PCSK9 levels, mice treated with mRNA-LNP alone saw a 5% reduction in LDL-C levels compared to pre-treatment levels. Mice treated with 2:1 DIVERT-NP:mRNA-LNP saw a reduction of 17% in LDL-C, significantly more than mRNA-LNP alone (**Figure 6E; Supplemental Figure 7D**). Thus, we demonstrate that co-administration of gene editing mRNA-LNP with DIVERT-NP generates improved efficacy without additional toxicity.

## Discussion

Here, we present an approach to improve the therapeutic efficacy of mRNA-LNPs without additional toxicity by shifting these particles to hepatocytes and away from Kupffer cells through competition. Through iterative design of decoy empty LNPs to compete mRNA-LNPs, we demonstrate that ionizable lipid is necessary for Kupffer cell uptake through modulating protein corona accumulation and driving particle competition, but the amount of ionizable lipid in the formulation is mutable. Specifically, the percentage of ionizable lipid present in mRNA-LNP formulations has been optimized for mRNA encapsulation and endosomal escape, neither of which is required for nanoparticle uptake or competition. Following a titration of ionizable lipid and screening *in vitro* for endosomal escape, we identified a DIVERT-NP formulation that maximized ionizable lipid content for the purposes of protein corona accumulation while minimizing endosomal escape and subsequent toxicity. We then validated these results in *in vivo* toxicity models to demonstrate that DIVERT-NP resulted in significantly less inflammation and hepatotoxicity than mRNA-LNP and unmodified empty LNPs formulations. Specifically, we demonstrated that the reduced per nanoparticle ionizable lipid load allows for the dosing of more total ionizable lipid without toxicity in several orthogonal *in vitro* and *in vivo* assays, emphasizing the role of endosomal escape in the observed *in vivo* toxicity of mRNA-LNPs.

After establishing the minimal toxicity profile of DIVERT-NP, we demonstrated at a whole animal, organ, and single cell level that the co-administration of DIVERT-NP with mRNA-LNPs can drive improved mRNA translation and overall protein production at a fixed mRNA-LNP dose. Specifically, we observe 63% improvements in cumulative protein expression, primarily in the liver with secondary effects at extrahepatic tissue like the lung. Using dye-labeled nanoparticles, we determined that DIVERT operates through a rapid redistribution of mRNA-LNP away from Kupffer cells and to hepatocytes driven by near-quantitative competition with mRNA-LNPs in Kupffer cells. Critically, this is distinct from existing approaches for mononuclear phagocyte system evasion that saturate, deplete, or alter cell state of Kupffer cells, relying instead on active competition.

We then showed that this strategy can be applied to several ionizable lipids, each requiring a degree of optimization. Mechanistically, we demonstrate that the efficacy of DIVERT for a given ionizable lipid is correlated to the decoy’s ability to recruit a competitive protein corona upon plasma exposure. Using the best performing ionizable lipid, CKK-E12, we evaluated our strategy in two therapeutically relevant models: protein replacement therapy and therapeutic Cas9-based gene editing. We were able to achieve a 100% improvement in secreted human erythropoietin production from the same fixed mRNA-LNP dose, thereby unlocking untapped therapeutic potential of mRNA-LNPs. In our gene editing model, we achieved a 120% increase in insertions/deletions with no additional hepatotoxicity.

Interestingly, we observed that for the gene editing model, which operates at higher mRNA-LNP doses and therefore higher decoy doses, there was no additional benefit from 5:1 DIVERT-NP:mRNA-LNP as compared to 2:1 (**Supplementary Figure 7C**). From the single cell flow cytometry data, we observed that there is a degree of competition between DIVERT-NP and mRNA-LNP occurring at the hepatocyte level. We suspect that this is due to bolus injection of mRNA-LNPs and DIVERT-NPs in mouse models, which instantaneously overcomes the Kupffer cells’ capacity for uptake^51^. We hypothesize that in practice, the clinical standard of infusions on the order of hours for mRNA-LNP would benefit from constant competition from a decoy nanoparticle where high instantaneous particle administration, as in the case of KC saturation, is avoided for reactogenicity reasons. However, further studies would need to be performed to determine if this apparent benefit ceiling for DIVERT-NP abrogates when mRNA-LNP is administered via infusion as opposed to bolus injection. To enable clinical translation of DIVERT-NP co-administration as an approach for gene therapies, further toxicological studies need to be performed to assess reactogenicity and immunogenicity in large animal models where baseline inflammation is non-negligible.

Ultimately, the development of improved *in vivo* gene therapy modalities remains a challenge. A significant amount of work has been performed by the field to identify the most potent ionizable lipids that maximally rupture endosomes and release mRNA content cytosolically. However, we contend that such approaches are inherently limited as toxicity is often linked to endosomal escape. Therefore, technologies and approaches that influence nanoparticle trafficking as opposed to endosomal escape may be better suited for the outstanding problem. The most prominent approaches involve mononuclear phagocyte system (MPS) evasion. In recent years, it has been applied specifically to mRNA-LNPs. For example, liposomal saturation of Kupffer cells has been shown to modestly increase secreted protein production by 30%^31^. However, such approaches necessitate high lipid doses, have unclear effects on Kupffer cell state, and influence clearance of other materials by Kupffer cells. Another example involving the systemic pre-administration of high doses of glucocorticoid has been shown to improve protein production by about 25% and improve gene editing modalities by about 50%, when assessing indel generation^34^. Yet high-dose systemic administration of glucocorticoids lacks translatability. Therefore, there remains a gap in our current strategies for MPS evasion, as existing strategies either lack significant efficacy improvements or are clinically impractical due to toxicity or dosing concerns. Here, we present DIVERT-NP co-administration as a clinically relevant and generalizable strategy to dramatically improve the efficacy of mRNA-LNPs without eliciting additional toxicity. Critically, DIVERT-NP operates through transient competition of Kupffer cell uptake and is designed with inherently reduced immunogenicity. By improving the delivery of cargo-loaded LNPs to hepatocytes without themselves eliciting an additional immune response, DIVERT-NPs offer an approach to decouple the toxicity and efficacy of mRNA-LNP gene therapies. For novel ionizable lipids or existing clinical programs, we present a roadmap for the identification of effective and safe decoys, utilizing the same lipids as mRNA-LNPs, through parallel assessment of endosomal escape and protein corona accumulation. In the future, the implementation of DIVERT-NP co-administration could help to improve the safety-efficacy profile of mRNA-LNPs for protein replacement therapy and gene editing applications in the clinic.

## Methods

### Materials

Luciferase, human erythropoietin, and Cas9 mRNA was purchased from TriLink Technologies (San Diego, CA). Cy5-labeled luciferase-encoding mRNA was synthesized through *in vitro* transcription using a MEGAScript kit (ThermoFisher, Waltham, MA) with 1:3 Cy5-UTP:UTP substitution (ApexBio, Houston, TX). sgRNA against murine PCSK9 was synthesized by IDT (Newark, NJ). Ionizable lipids (Dlin-MC3-DMA, SM-102, CKK-E12, OF-02 306Oi10, C12-200, and LP-01) were purchased from Cayman Chemical and DSPC, DOPE, cholesterol, DMG-PEG2k, and 14:0 PEG2000 PE were purchased by Avanti Polar Lipids. Lipopolysaccharides from Escherichia coli O111:B4 were purchased from Millipore Sigma (Burlington, MA).

### Lipid Nanoparticle Synthesis

Ionizable lipids, phospholipids, cholesterol, and lipid-anchored polyethylene glycol (PEG) were reconstituted in ethanol. For mRNA-LNPs, mRNA was diluted into 10 mM citric acid buffer (Teknova, Hollister, CA). For empty LNPs, the same 10 mM citric acid buffer was used without mRNA. Ethanolic and aqueous solutions were mixed on a microfluidic device containing herringbone structures at a total flow rate of 2.4 mL/min (3:1 aqueous solution to ethanolic solution volume ratio). The resulting LNP solution was collected and dialyzed in Slide-A-Lyzer 20kDa casettes (ThermoFisher, Waltham, MA) against 1x Dulbecco’s phosphate-buffered saline (ThermoFisher, Waltham, MA) for 2 hours at room temperature. Prior to injection, LNPs were spin-concentrated using 100kDa Amicon Ultra Centrifugal filters (Millipore Sigma) to reach appropriate concentrations.

### LNP Physiochemical Characterization

LNP hydrodynamic radius and zeta potential was determined by dynamic light scattering on a Malvern Zetasizer Ultra (Malvern Pananalytical, Westborough, MA). Hydrodynamic radius was measured in 1x PBS while zeta potential was measured in deionized water. LNP charge at different pH was measured using LipidLaunch™ LNP Apparent pKa Assay Kit (Cayman Chemical, Ann Arbor, MI). For cryo-electron transmission microscopy sample preparation, 3 µL of the sample in buffer solution was applied to a lacey copper grid coated with a continuous carbon film. Excess sample on the grid was gently blotted using the Gatan Cryo Plunge III (Gatan, Pleasanton, CA), followed by rapid plunging into liquid ethane to vitrify the sample. The grid was then mounted on a Gatan 626 single tilt cryo-holder, which was subsequently inserted into the TEM column. Both the specimen and the holder tip were maintained at cryogenic temperatures with liquid nitrogen to ensure preservation throughout the transfer and imaging process. Imaging was performed on a JEOL 2100 FEG microscope (JEOL, Peabody, MA) using a minimum dose method to reduce electron beam damage to the sample. The microscope was operated at 200 kV, with magnifications between 10,000x and 60,000x to evaluate particle size and distribution. All images were captured using a Gatan 2k x 2k UltraScan CCD camera, ensuring high-quality image acquisition for subsequent analysis.

### Endosomal Rupture Assay and Puncta Quantification

Galectin-8-YFP MDA-MB-231 cells were kindly gifted by Prof. Craig Duvall (Vanderbilt University). Cells were cultured with DMEM supplemented with 10% FBS and 1% penicillin-streptomycin. Following plating, cells were allowed to seed on glass bottom 96-well plates for 24 hours. Unless specified otherwise, cells were treated with 3 μg/mL lipid nanoparticle or 20 μg/mL LLoMe for 6 hours. Wells were stained with Hoechst 33342 for 10 minutes at 1:2000 dilution and washed with 1x PBS several times before imaging via Zeiss LSM 880 confocal microscope. Images were quantified via an automated Python script, provided in supplemental materials. Code was generated with assistance from Claude and subsequently validated by authors. Briefly, cells are identified and segmented on Hoechst 33342 signal. Galectin-8 signal is then thresholded and puncta (concentration of YFP signal) are quantified. Puncta per nuclei are reported as an average across a given field of view (i.e., each data point is one field of view).

### Cell Viability and IRF Response Assay

RAW 264.7 (ATCC TIB-71) cells or RAW-Dual™ (InvivoGen, San Diego, CA) were cultured in DMEM supplemented with 10% FBS and 1% penicillin-streptomycin. Cells were seeded overnight on 96-well plates. Following treatment with varying amounts of lipid nanoparticle, RAW 264.7 cells were assessed for toxicity via MTS assay (Promega, Madison, WI). For IRF assessment, RAW-Dual cells were dosed with LNPs of increasing concentration for 8 hours and then fresh collection media was added for 16 hours. IRF was read out in the collection media using a Lucia luciferase assay according to manufacturer instructions.

### Protein Corona Isolation

BALB/c mice were terminally bled via cardiac puncture and blood was anticoagulated with equal volume of 10 mM EDTA in PBS. Plasma proteins were then isolated through qEV2 columns (Izon, Lyon, France), depleting particle-containing fractions. 100 μg of plasma protein, determined by A280, was then incubated with 100 μg of LNP for 1 hour at 37°C. Protein-bound LNPs were then isolated from free plasma protein via qEV2 columns. Particles were lysed by adding Triton-X 100 at a final concentration of 0.3% by volume. Corona proteins were then isolated via ReadyPrep™ 2-D Cleanup Kit for IEF (Bio-Rad, Hercules, California) before final resuspension in 1x Lamelli Buffer supplemented with 2-mercaptoethanol. Samples were stored at −20°C before proteomics analysis by the Koch Institute Biopolymers & Proteomics Core.

### In Vitro Competition Assay

RAW 264.7 (ATCC TIB-71) cells were seeded overnight on 96-well plates. Empty LNPs and luciferase-encoding mRNA-LNPs labeled with DiR were mixed in a tube at various ratios and then added to the wells for 24 hours. Cells were subsequently washed with 1x PBS. Using Luciferase Assay System (Promega, Madison, WI), cells were lysed and incubated with luciferin reagent to assess luminescence. Both luminescence and DiR fluorescence were measured using an Infinite F200 Pro reader (Tecan, Männedorf, Switzerland).

### Animal Models

All studies utilized female BALB/cJ mice (6-10 weeks) from Taconic Biosciences or Charles River Laboratory and were housed in the Koch Institute animal facility with a 12 hr light/12 hr dark cycle at 18-23°C and 50% humidity. All studies were approved by the Massachusetts Institute of Technology Committee on Animal Care (MIT Protocol 2301000462). LNPs were administered intravenously at doses ranging from 0.1 to 0.5 mg mRNA / kg. Decoys (eLNP and DIVERT-NP) were dosed relative to the lipid doses of associated mRNA-LNPs or as absolute lipid doses where applicable. For luciferase protein production *in vivo*, mice were injected intraperitoneally 6 hours after LNP administration, unless specified otherwise, with 200 μL of 15 mg/mL D-luciferin (GoldBio, St. Louis, MO) in PBS. Approximately 15 minutes after injection, whole mice were sedated with isoflurane and imaged on an IVIS Spectrum (PerkinElmer, Shelton, CT) in bioluminescence mode. In the case of excised organs, mice were injected intraperitoneally with D-luciferin as before but then euthanized and organs excised. Organs were then imaged as before using IVIS Spectrum approximately 15-20 minutes following luciferin administration. For blood-based assays, retroorbital bleeds were performed using non-heparinized tubes and blood was displaced into an equal volume of 10 mM EDTA in PBS before centrifugal separation of plasma components at 2000g.

### Toxicity Assessments

TNF-α, AST, and ALT levels in plasma were determined via ELISA (ThermoFisher). Where specified, following euthanization of mice, excised liver samples were fixed in 4% paraformaldehyde in PBS overnight before transferring to 70% ethanol. Samples were handed off to the KI Histology core for paraffin embedding, sectioning, and H&E staining. For multiplexed cytokine analysis, blood was sampled 4 hours after administration and assayed using the Biolegend LegendPlex™ Mouse Cytokine Release Syndrome kit according to manufacturer instructions. Cytokine release index was computed as ∑_i_*log*_2_(*i*) where *i* is the fold change in each cytokine’s expression above each cytokine’s limit of detection.

### Liver Single Cell Biodistribution

DiR-labeled mRNA-LNPs were administered to mice with or without DIVERT-NP (unlabeled). One hour later, mice were anesthesized and perfused via the inferior vena cava with 15 mL of 5mM EGTA in HBSS followed by DMEM (low glucose) containing 15 mg Collagenase IV / mL. Livers were excised and single cellularized using a 70 μm cell strainer. For hepatocytes, single cell suspensions were directly stained with ASGR1 antibody (ThermoFisher CL488-11739) and Calcein Blue AM (Invitrogen). For non-parenchymal cells (e.g., Kupffer cells), single cell suspensions were spun for 5 minutes at 60xg to sediment hepatocytes. Supernatant was transferred and stained with F4/80 antibody (ThermoFisher 11-4801-82) and Calcein Blue AM.

### Therapeutic Models

For secreted protein models, human erythropoietin (hEPO)-encoding mRNA was delivered alongside DIVERT-NP. 6 hours after administration, plasma was obtained retro-orbitally and then assayed via ELISA (Abcam, Cambridge, UK). For *Pcsk9* gene editing, plasma was obtained from each mouse before therapeutic administration. Cas9 mRNA (Trilink) and sgRNA (IDT) targeting murine *Pcsk9* (GCCCCAUGUGGAGUACAUUG) were co-encapsulated in LNPs. sgRNA contained phosphorothioate bonds and 2’OMe modifications as previously decribed^48^. 24 hours after LNP administration, plasma was sampled for liver transaminases, measured by ELISA (Abcam). 10 days after LNP administration, plasma was sampled again for determination of plasma PCSK9 levels (Proteintech, Rosemont, IL). LDL-C levels were compared between pre-treatment levels and day 10 levels using an LDL-C assay kit (Crystal Chem, Itasca, IL). For indel analysis, livers were excised from mice on day 10 and homogenized briefly using gentleMACS™ C Tubes on a gentleMACS® Octo Dissociator (Miltenyi Biotec, Rhineland, Germany). gDNA was extracted using Monarch® Spin gDNA Extraction Kit (New England Biolabs, Ipswich, MA). The murine *Pcsk9* locus was then amplified via PCR using the following primers: 5’-GATTCCTGACCACATCCCTGAA-3’ and 5’-AGGGGCATTTGAGGGAAAACTC-3’. PCR amplicon was then submitted for next generation sequencing (Plasmidsaurus, San Francisco, CA). Indels were quantified using CRISPResso2 with default settings^52^.

### Statistical Analysis

Statistical analysis was performed with GraphPad Prism 11. When 2 groups were compared, one-tailed, unpaired student t-tests were utilized. When 3 or more groups were involved, one-way ANOVAs with multiple comparisons were utilized to assess statistical differences between groups. When 2 or more groups were compared over two or more parameters, two-way ANOVAs with multiple comparisons were used. For protein corona comparisons, groups were compared using a Mann-Whitney test with Benjamini-Hochberg correction for multiple hypotheses testing. P-values were reported as “n.s.” for statistically insignificant results and *, **, ***, and **** for significant results with p-values ≤ 0.05, 0.01, 0.001, and 0.0001, respectively.

## Data Availability Statement

The data that support the findings of this study are available from the corresponding author upon reasonable request.

## Acknowledgements

The authors would like to thank Lian-Ee Ch’ng, Sue Kangiser, and Laura Charlesworth for providing administrative support. We would like to thank members of the Koch Institute (KI) Histology core including Kathleen S. Cormier, Tuan Luo, Weija Zhang, and Charlene Condon for their assistance with histology. We would also like to acknowledge Dr. Magalie Boucher, DVM, MS, DACVP, for the histopathological evaluation of the samples. Experimental schematics were generated using BioRender.com. We would like to thank members of the KI Nanotechnology core including Dr. Abigail Lytton-Jean and Dr. DongSoo Yun for their assistance in obtaining cryo-EM images. We further thank Heather Amoroso and Richard P. Schiavoni from the KI Biopolymers and Proteomics core for their assistance in obtaining proteomics data. We would like to thank Ellie Wenger, Application Scientist at Spectradyne, for performing the measurements and data analysis of particle mixing on Spectradyne ARC™. Finally, we would like to thank Prof. Craig Duvall and Dr. Justin Lo from Vanderbilt University for providing Gal8-YFP MDA-MB-231 cells as well as guidance on use of these cells.

## Funding Statement

This work was supported by the Marble Center for Cancer Nanomedicine at the MIT Koch Institute, Howard Hughes Medical Institute, and Ludwig Cancer Research. D.M.K. is supported by award Number T32GM007753 and T32GM144273 from the National Institute of General Medical Sciences. The content of this manuscript is solely the responsibility of the authors and does not necessarily represent the official views of the National Institute of General Medical Sciences or the National Institutes of Health. L.C.P. acknowledges La Caixa Foundation, Rafael del Pino Foundation, and the Ludwig Center at MIT’s Koch Institute for fellowship support. S.K.P. acknowledges support from the National Science Foundation Graduate Research Fellowship. S.N.B. is a Howard Hughes Medical Institute Investigator.

## Author Contributions

Conceptualization, S.K.P and S.N.B.; methodology S.K.P.; investigation, S.K.P., D.M.K., K.C., V.K., S.K.E., L.C.P., H.F.; writing—original draft, S.K.P., H.F., S.N.B.; writing—review and editing, all authors; funding acquisition, resources, and supervision S.N.B.

## Competing Interests

S.N.B. reports interests in Ropirio Therapeutics, Earli Inc., Sunbird Bio, Satellite Bio, Catalio Capital, Port Therapeutics, Matrisome Bio, Xilio Therapeutics, Ochre Bio, Impilo Therapeutics, Vertex Pharmaceuticals, Moderna, Johnson & Johnson, and Owlstone—which were not involved in this study. S.N.B.’s interests are reviewed and managed under MIT’s policies for potential conflicts of interest. S.K.P. and S.N.B. have filed patent applications on this work through MIT. The other authors declare no competing interests.

## References

1. Aravalli, R. N., Belcher, J. D. & Steer, C. J. Liver-targeted gene therapy: Approaches and challenges. Liver Transpl 21, 718–737 (2015).

2. Puzzo, F. & Kay, M. A. The deLIVERed promises of gene therapy: Past, present, and future of liver-directed gene therapy. Molecular Therapy 33, 1966–1987 (2025).

3. Arjunan, P. et al. Lipid-nanoparticle-enabled nucleic acid therapeutics for liver disorders. Acta Pharmaceutica Sinica B 14, 2885–2900 (2024).

4. Hou, X., Zaks, T., Langer, R. & Dong, Y. Lipid nanoparticles for mRNA delivery. Nat Rev Mater 6, 1078–1094 (2021).

5. Kaiser, J. Decades after a tragic failure, gene therapy successfully treats a rare liver disease. Science (2021) doi:10.1126/science.abj5303.

6. Binici, B., Rattray, Z., Zinger, A. & Perrie, Y. Exploring the impact of commonly used ionizable and pegylated lipids on mRNA-LNPs: A combined in vitro and preclinical perspective. Journal of Controlled Release 377, 162–173 (2025).

7. Han, X. et al. An ionizable lipid toolbox for RNA delivery. Nat Commun 12, 7233 (2021).

8. Tremblay, F., et al. A potent epigenetic editor targeting human PCSK9 for durable reduction of low-density lipoprotein cholesterol levels. Nat Med 31, 1329–1338 (2025).

9. Gurung, S., Perocheau, D., Ghosh, R., Hart, S. L. & Baruteau, J. Delivering the Message: Translating MRNA Therapy for Liver Inherited Metabolic Diseases. J of Inher Metab Disea 48, e70078 (2025).

10. Lee, Y., Jeong, M., Park, J., Jung, H. & Lee, H. Immunogenicity of lipid nanoparticles and its impact on the efficacy of mRNA vaccines and therapeutics. Exp Mol Med 55, 2085–2096 (2023).

11. He, Y., Wang, Y., Wang, L., Jiang, W. & Wilhelm, S. Understanding nanoparticle-liver interactions in nanomedicine. Expert Opinion on Drug Delivery 21, 829–843 (2024).

12. Hosseini-Kharat, M., Bremmell, K. E. & Prestidge, C. A. Why do lipid nanoparticles target the liver? Understanding of biodistribution and liver-specific tropism. Molecular Therapy Methods & Clinical Development 33, 101436 (2025).

13. Lin, C. et al. Exceptional Uptake, Limited Protein Expression: Liver Macrophages Lost in Translation of Synthetic mRNA. Advanced Science 12, 2409729 (2025).

14. Chaudhary, N. et al. Amine headgroups in ionizable lipids drive immune responses to lipid nanoparticles by binding to the receptors TLR4 and CD1d. *Nat*. Biomed. Eng 8, 1483–1498 (2024).

15. Zelkoski, A. E. et al. Ionizable lipid nanoparticles of mRNA vaccines elicit NF-κB and IRF responses through toll-like receptor 4. npj Vaccines 10, 73 (2025).

16. Filion, M. C. & Phillips, N. C. Toxicity and immunomodulatory activity of liposomal vectors formulated with cationic lipids toward immune effector cells. Biochimica et Biophysica Acta (BBA) - Biomembranes 1329, 345–356 (1997).

17. Kedmi, R., Ben-Arie, N. & Peer, D. The systemic toxicity of positively charged lipid nanoparticles and the role of Toll-like receptor 4 in immune activation. Biomaterials 31, 6867–6875 (2010).

18. Omo-Lamai, S. et al. Limiting endosomal damage sensing reduces inflammation triggered by lipid nanoparticle endosomal escape. Nat. Nanotechnol. 20, 1285–1297 (2025).

19. Bin-Kamran, A. et al. Role of Hepatic Macrophages in Acute and Chronic Injury and Repair. Georgetown Medical Review 6, (2022).

20. Ju, C. & Tacke, F. Hepatic macrophages in homeostasis and liver diseases: from pathogenesis to novel therapeutic strategies. Cell Mol Immunol 13, 316–327 (2016).

21. Longhurst, H. J. et al. CRISPR-Cas9 In Vivo Gene Editing of *KLKB1* for Hereditary Angioedema. N Engl J Med 390, 432–441 (2024).

22. Gillmore, J. D. et al. Nexiguran Ziclumeran Gene Editing in Hereditary ATTR with Polyneuropathy. N Engl J Med 393, 1375–1386 (2025).

23. Hooper, A. J., Tang, X. L. & Burnett, J. R. VERVE-101, a CRISPR base-editing therapy designed to permanently inactivate hepatic PCSK9 and reduce LDL-cholesterol. Expert Opinion on Investigational Drugs 33, 753–756 (2024).

24. Dong, Y. et al. Lipopeptide nanoparticles for potent and selective siRNA delivery in rodents and nonhuman primates. Proc Natl Acad Sci U S A 111, 3955–3960 (2014).

25. Padilla, M. S. et al. Branched endosomal disruptor (BEND) lipids mediate delivery of mRNA and CRISPR-Cas9 ribonucleoprotein complex for hepatic gene editing and T cell engineering. Nat Commun 16, 996 (2025).

26. Hajj, K. A. et al. A Potent Branched-Tail Lipid Nanoparticle Enables Multiplexed mRNA Delivery and Gene Editing *In Vivo*. Nano Lett. 20, 5167–5175 (2020).

27. Han, X. et al. Plug-and-play assembly of biodegradable ionizable lipids for potent mRNA delivery and gene editing in vivo. Preprint at 10.1101/2025.02.25.640222 (2025).

28. Han, X. et al. An ionizable lipid toolbox for RNA delivery. Nat Commun 12, 7233 (2021).

29. Bates, S. M. et al. The kinetics of endosomal disruption reveal differences in lipid nanoparticle induced cellular toxicity. Journal of Controlled Release 386, 114047 (2025).

30. Herrera, M., Kim, J., Eygeris, Y., Jozic, A. & Sahay, G. Illuminating endosomal escape of polymorphic lipid nanoparticles that boost mRNA delivery. Biomater. Sci. 9, 4289–4300 (2021).

31. Saunders, N. R. M. et al. A Nanoprimer To Improve the Systemic Delivery of siRNA and mRNA. Nano Lett. 20, 4264–4269 (2020).

32. Martin-Alonso, C. et al. Priming agents transiently reduce the clearance of cell-free DNA to improve liquid biopsies. Science 383, eadf2341 (2024).

33. Martin-Alonso, C. et al. Priming agents transiently reduce the clearance of cell-free DNA to improve liquid biopsies. Science 383, eadf2341 (2024).

34. Li, L. et al. Glucocorticoid pre-administration improves LNP-mRNA mediated protein replacement and genome editing therapies. International Journal of Pharmaceutics 672, 125282 (2025).

35. Yuan, Z. et al. Transient Macrophage Depletion Circumvents Scavenging and Redirects Biodistribution of mRNA-Lipid Nanoparticles. ACS Nano 19, 14422–14433 (2025).

36. Yang, L., Ye, Y. & Cai, L. Above the dose threshold: a simple way to improve the delivery efficiency of nanomedicine. Sig Transduct Target Ther 5, 272 (2020).

37. Ouyang, B. et al. The dose threshold for nanoparticle tumour delivery. Nat. Mater. 19, 1362–1371 (2020).

38. Alameh, M.-G. et al. Lipid nanoparticles enhance the efficacy of mRNA and protein subunit vaccines by inducing robust T follicular helper cell and humoral responses. Immunity 55, 1136–1138 (2022).

39. Sharma, P., Hoorn, D., Aitha, A., Breier, D. & Peer, D. The immunostimulatory nature of mRNA lipid nanoparticles. Advanced Drug Delivery Reviews 205, 115175 (2024).

40. Kauffman, K. J. et al. Optimization of Lipid Nanoparticle Formulations for mRNA Delivery in Vivo with Fractional Factorial and Definitive Screening Designs. Nano Lett. 15, 7300–7306 (2015).

41. Cullis, P. R. & Hope, M. J. Lipid Nanoparticle Systems for Enabling Gene Therapies. Molecular Therapy 25, 1467–1475 (2017).

42. Adams, D. et al. Patisiran, an RNAi Therapeutic, for Hereditary Transthyretin Amyloidosis. N Engl J Med 379, 11–21 (2018).

43. Akinc, A. et al. The Onpattro story and the clinical translation of nanomedicines containing nucleic acid-based drugs. Nat. Nanotechnol. 14, 1084–1087 (2019).

44. Amici, A., Pozzi, D., Marchini, C. & Caracciolo, G. The Transformative Potential of Lipid Nanoparticle– Protein Corona for Next-Generation Vaccines and Therapeutics. *Mol*. Pharmaceutics 20, 5247–5253 (2023).

45. Paunovska, K. et al. The Extent to Which Lipid Nanoparticles Require Apolipoprotein E and Low-Density Lipoprotein Receptor for Delivery Changes with Ionizable Lipid Structure. Nano Lett. 22, 10025–10033 (2022).

46. Xue, L. et al. Combinatorial design of siloxane-incorporated lipid nanoparticles augments intracellular processing for tissue-specific mRNA therapeutic delivery. Nat. Nanotechnol. 20, 132–143 (2025).

47. Zhang, L. et al. Effect of mRNA-LNP components of two globally-marketed COVID-19 vaccines on efficacy and stability. npj Vaccines 8, 156 (2023).

48. Finn, J. D., et al. A Single Administration of CRISPR/Cas9 Lipid Nanoparticles Achieves Robust and Persistent In Vivo Genome Editing. Cell Reports 22, 2227–2235 (2018).

49. Fenton, O. S., et al. Bioinspired Alkenyl Amino Alcohol Ionizable Lipid Materials for Highly Potent In Vivo mRNA Delivery. Advanced Materials 28, 2939–2943 (2016).

50. Miao, L. et al. Synergistic lipid compositions for albumin receptor mediated delivery of mRNA to the liver. Nat Commun 11, 2424 (2020).

51. Ouyang, B. et al. The dose threshold for nanoparticle tumour delivery. Nat. Mater. 19, 1362–1371 (2020).

52. Clement, K. et al. CRISPResso2 provides accurate and rapid genome editing sequence analysis. Nat Biotechnol 37, 224–226 (2019).

