## Supplementary Materials for "Inert decoy lipid nanoparticles for safer RNA therapies"

*Corresponding author: [snbhatia@mit.edu](mailto:snbhatia@mit.edu)

**Supplementary Figure 1: Further characterization of decoy nanoparticle library**

**Supplementary Figure 2: Structural and functional characterization of DIVERT-NP relative to mRNA-LNP**

**Supplementary Figure 3: *In vivo* toxicity of DIVERT-NP and eLNP in a model of pre-existing inflammation**

**Supplementary Figure 4: Assessing exchange of lipids between DIVERT-NP and mRNA-LNP upon mixing**

**Supplementary Figure 5: Flow cytometry gating strategies**

**Supplementary Figure 6: Generalization and reoptimization of DIVERT to other ionizable lipids**

**Supplementary Figure 7: Toxicity and efficacy of DIVERT-NP co-administration in gene editing models**

**Supplemental Document 1: Gal8 puncta quantification per nuclei Python script**

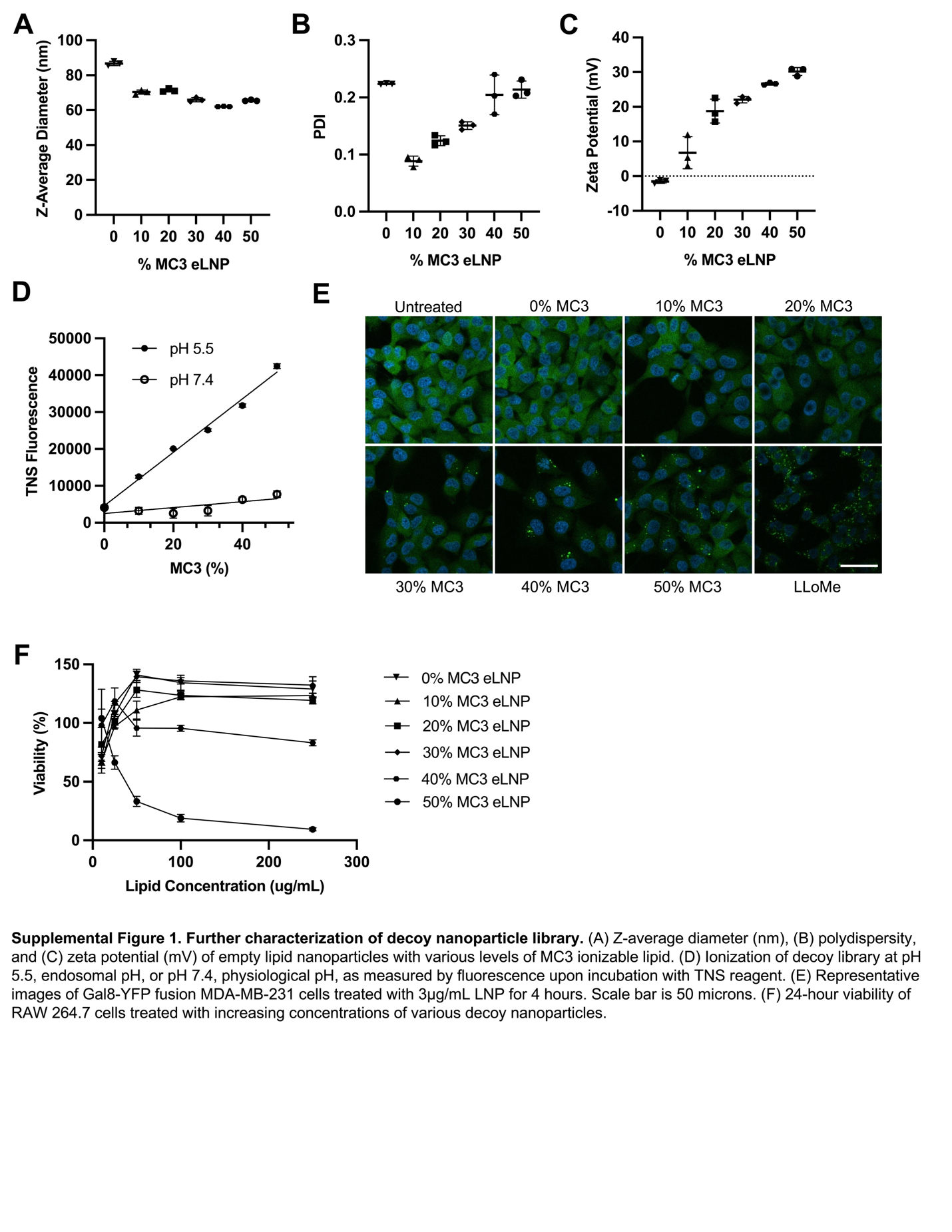

**Supplemental Figure 1.** **Further characterization of decoy nanoparticle library.** (A) Z-average diameter (nm), (B) polydispersity, and (C) zeta potential (mV) of empty lipid nanoparticles with various levels of MC3 ionizable lipid. (D) Ionization of decoy library at pH 5.5, endosomal pH, or pH 7.4, physiological pH, as measured by fluorescence upon incubation with TNS reagent. (E) Representative images of Gal8-YFP fusion MDA-MB-231 cells treated with 3µg/mL LNP for 4 hours. Scale bar is 50 microns. (F) 24-hour viability of RAW 264.7 cells treated with increasing concentrations of various decoy nanoparticles.

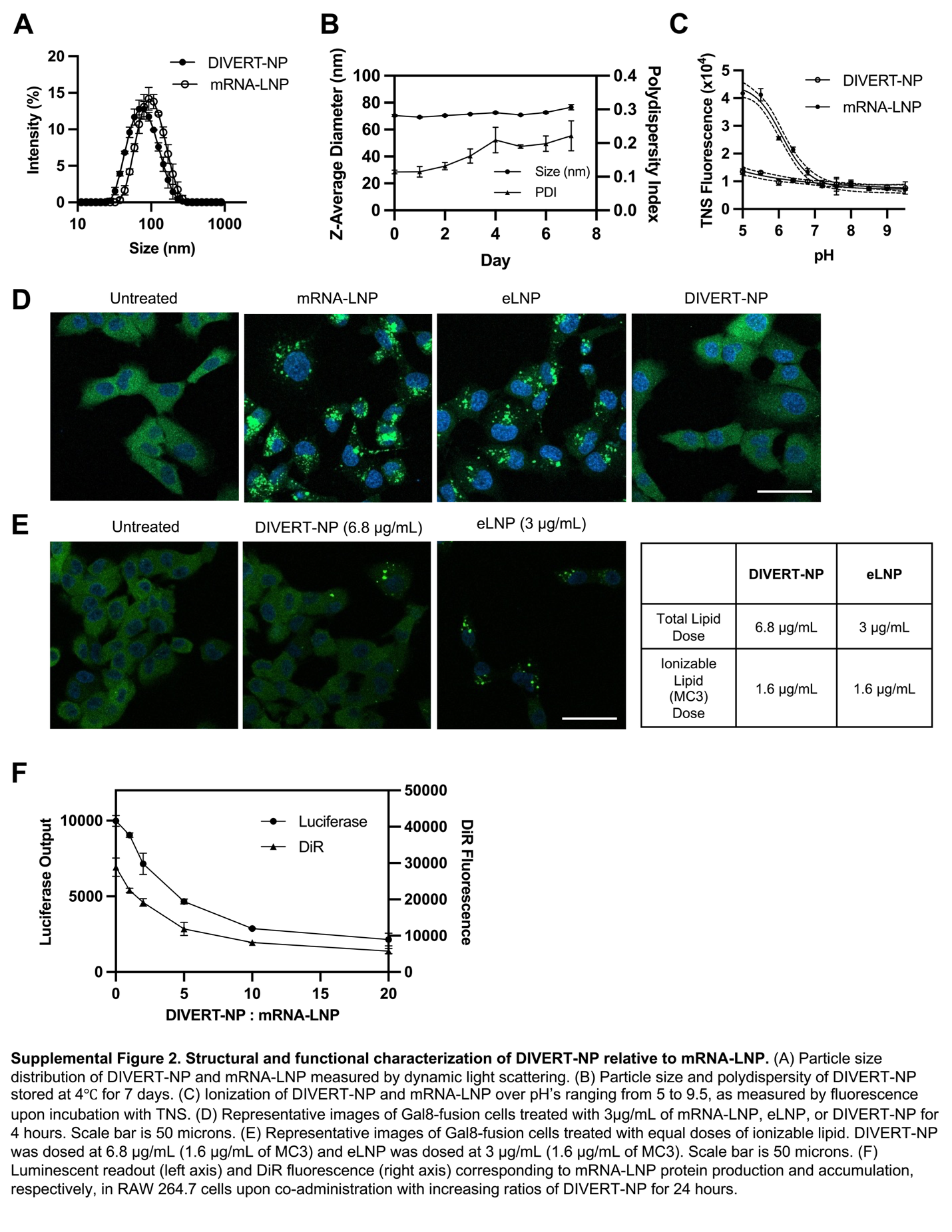

**Supplemental Figure 2. Structural and functional characterization of DIVERT-NP relative to mRNA-LNP.** (A) Particle size distribution of DIVERT-NP and mRNA-LNP measured by dynamic light scattering. (B) Particle size and polydispersity of DIVERT-NP stored at 4℃ for 7 days. (C) Ionization of DIVERT-NP and mRNA-LNP over pH’s ranging from 5 to 9.5, as measured by fluorescence upon incubation with TNS. (D) Representative images of Gal8-fusion cells treated with 3µg/mL of mRNA-LNP, eLNP, or DIVERT-NP for 4 hours. Scale bar is 50 microns. (E) Representative images of Gal8-fusion cells treated with equal doses of ionizable lipid. DIVERT-NP was dosed at 6.8 µg/mL (1.6 µg/mL of MC3) and eLNP was dosed at 3 µg/mL (1.6 µg/mL of MC3). Scale bar is 50 microns. (F) Luminescent readout (left axis) and DiR fluorescence (right axis) corresponding to mRNA-LNP protein production and accumulation, respectively, in RAW 264.7 cells upon co-administration with increasing ratios of DIVERT-NP for 24 hours.

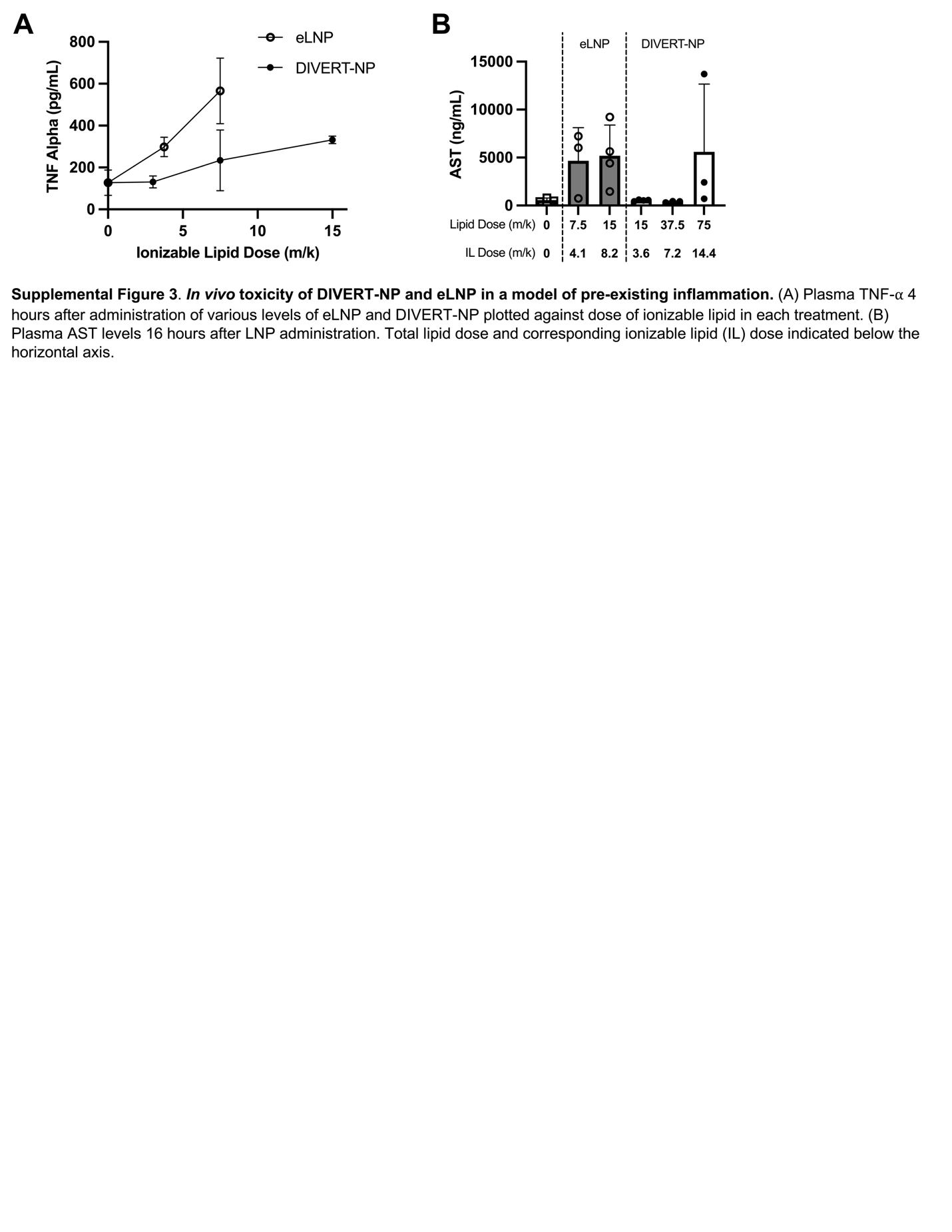

**Supplemental Figure 3**. ***In vivo* toxicity of DIVERT-NP and eLNP in a model of pre-existing inflammation.** (A) Plasma TNF-⍺ 4 hours after administration of various levels of eLNP and DIVERT-NP plotted against dose of ionizable lipid in each treatment. (B) Plasma AST levels 16 hours after LNP administration. Total lipid dose and corresponding ionizable lipid (IL) dose indicated below the horizontal axis.

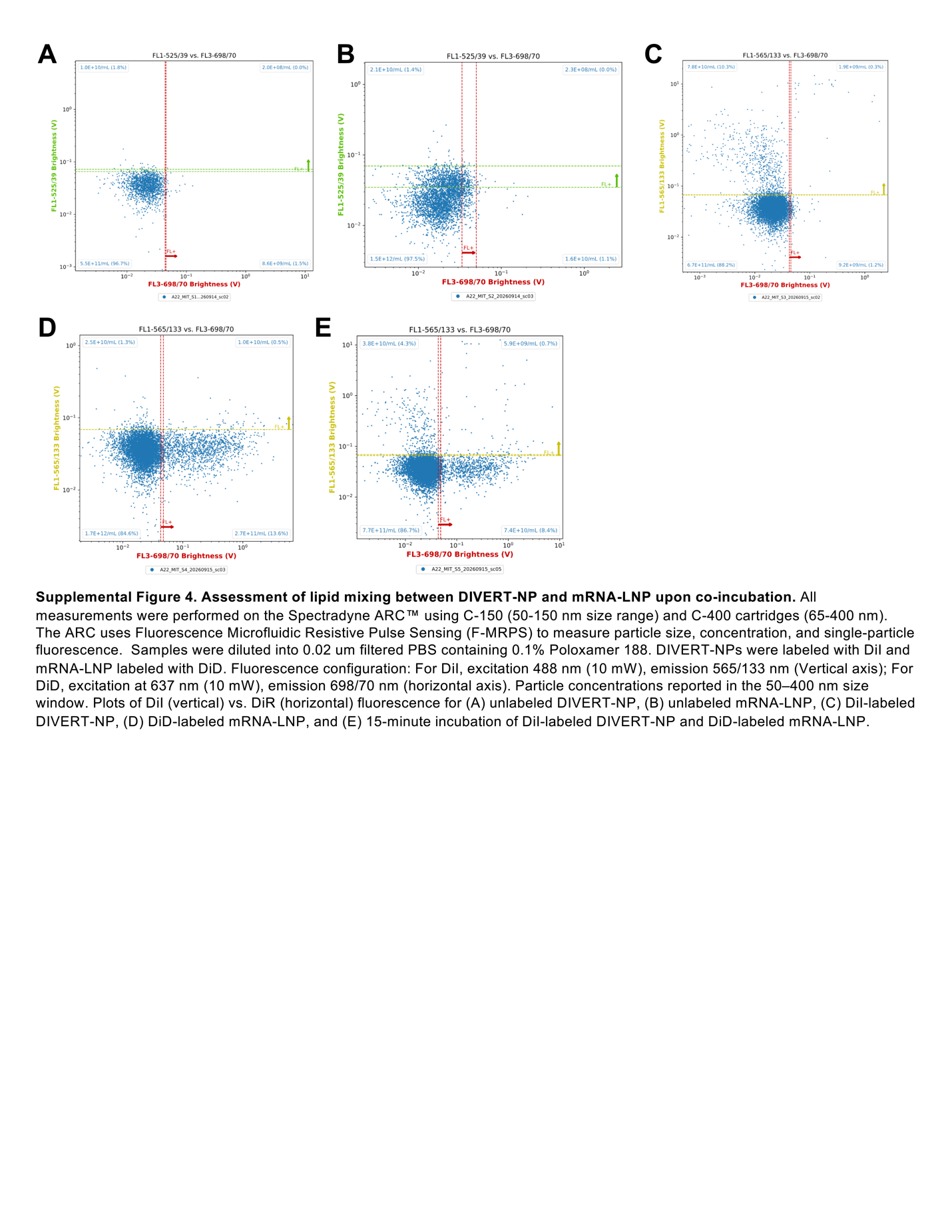

**Supplemental Figure 4. Assessment of lipid mixing between DIVERT-NP and mRNA-LNP upon co-incubation.** All measurements were performed on the Spectradyne ARC™ using C-150 (50-150 nm size range) and C-400 cartridges (65-400 nm). The ARC uses Fluorescence Microfluidic Resistive Pulse Sensing (F-MRPS) to measure particle size, concentration, and single-particle fluorescence. Samples were diluted into 0.02 um filtered PBS containing 0.1% Poloxamer 188. DIVERT-NPs were labeled with DiI and mRNA-LNP labeled with DiD. Fluorescence configuration: For DiI, excitation 488 nm (10 mW), emission 565/133 nm (Vertical axis); For DiD, excitation at 637 nm (10 mW), emission 698/70 nm (horizontal axis). Particle concentrations reported in the 50–400 nm size window. Plots of DiI (vertical) vs. DiR (horizontal) fluorescence for (A) unlabeled DIVERT-NP, (B) unlabeled mRNA-LNP, (C) DiI-labeled DIVERT-NP, (D) DiD-labeled mRNA-LNP, and (E) 15-minute incubation of DiI-labeled DIVERT-NP and DiD-labeled mRNA-LNP.

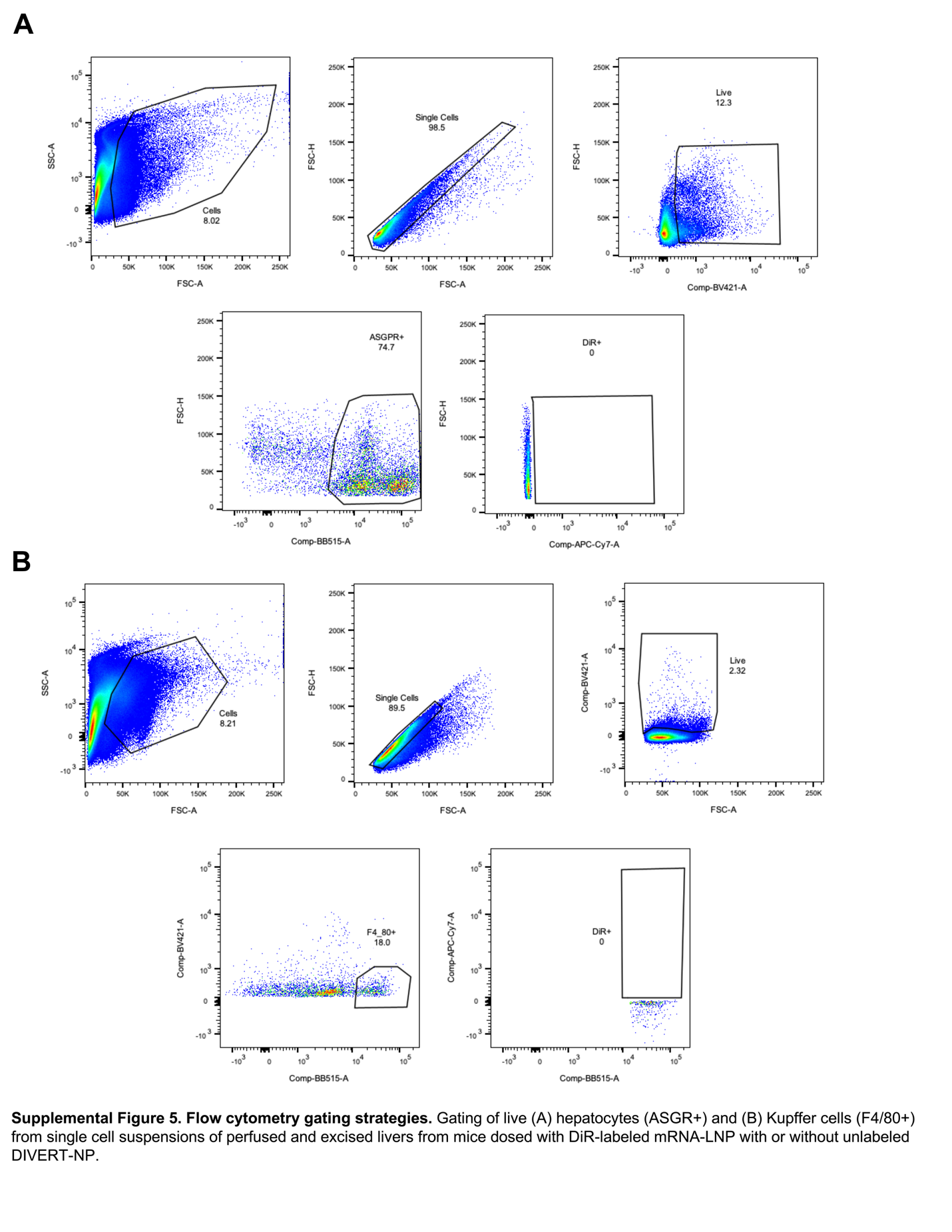

**Supplemental Figure 5. Flow cytometry gating strategies.** Gating of live (A) hepatocytes (ASGR+) and (B) Kupffer cells (F4/80+) from single cell suspensions of perfused and excised livers from mice dosed with DiR-labeled mRNA-LNP with or without unlabeled DIVERT-NP.

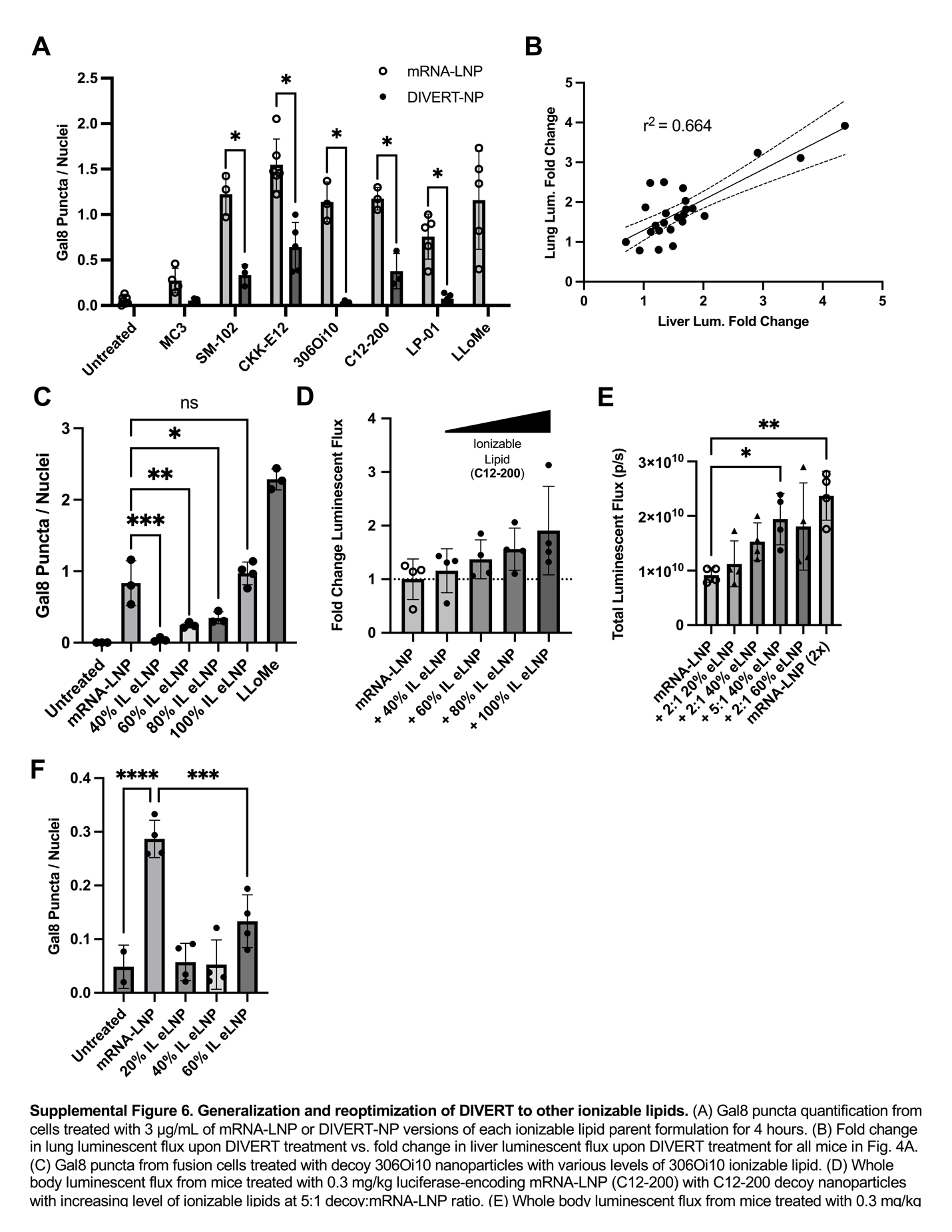

**Supplemental Figure 6. Generalization and reoptimization of DIVERT to other ionizable lipids.** (A) Gal8 puncta quantification from cells treated with 3 µg/mL of mRNA-LNP or DIVERT-NP versions of each ionizable lipid parent formulation for 4 hours. (B) Fold change in lung luminescent flux upon DIVERT treatment vs. fold change in liver luminescent flux upon DIVERT treatment for all mice in Fig. 4A. (C) Gal8 puncta from fusion cells treated with decoy 306Oi10 nanoparticles with various levels of 306Oi10 ionizable lipid. (D) Whole body luminescent flux from mice treated with 0.3 mg/kg luciferase-encoding mRNA-LNP (C12-200) with C12-200 decoy nanoparticles with increasing level of ionizable lipids at 5:1 decoy:mRNA-LNP ratio. (E) Whole body luminescent flux from mice treated with 0.3 mg/kg luciferase-encoding mRNA-LNP (CKK-E12) with CKK-E12 decoy nanoparticles with increasing level of ionizable lipids at 2:1 or 5:1 decoy:mRNA-LNP ratio. (F) Gal8 puncta from fusion cells treated with decoy CKK-E12 nanoparticles with various levels of CKK-E12 ionizable lipid.

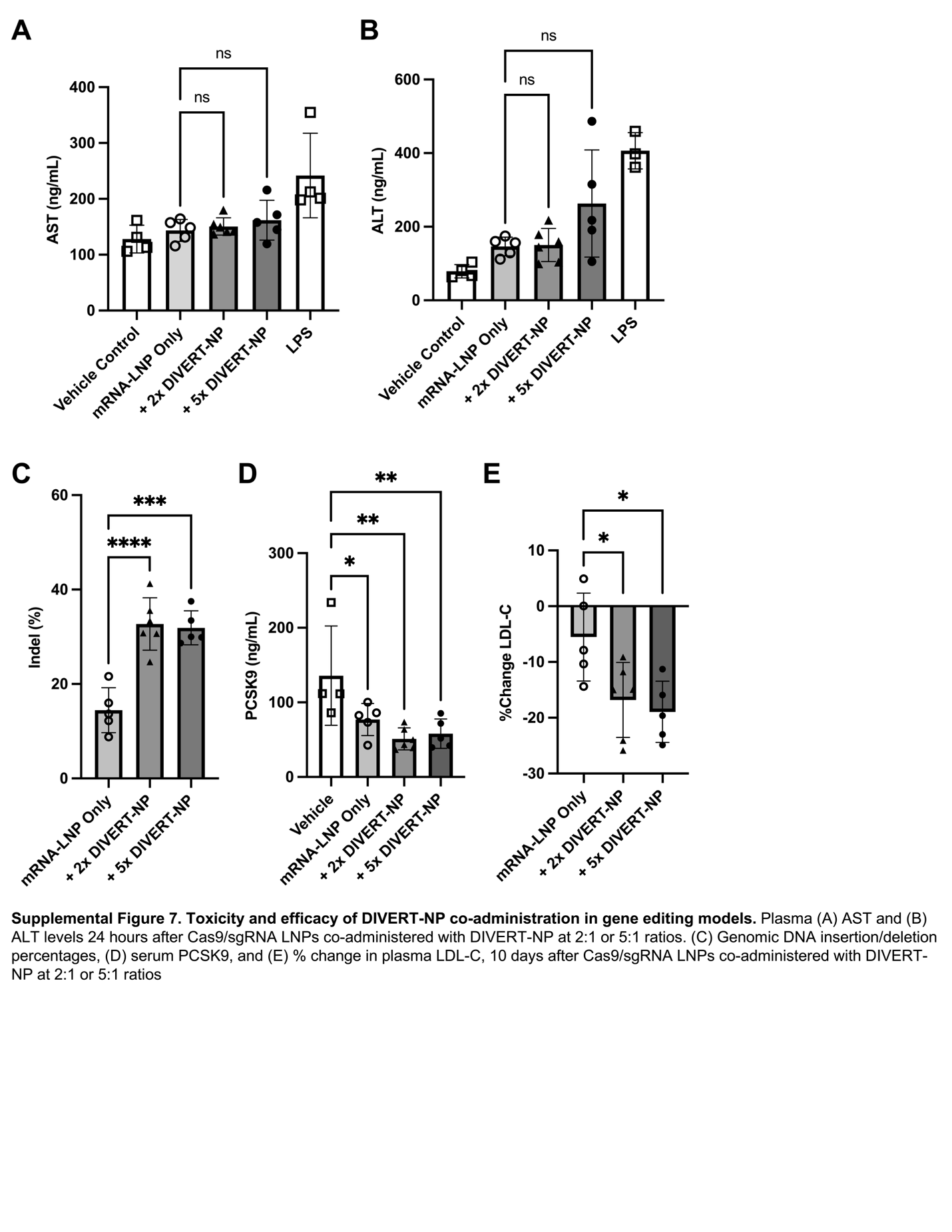

**Supplemental Figure 7. Toxicity and efficacy of DIVERT-NP co-administration in gene editing models.** Plasma (A) AST and (B) ALT levels 24 hours after Cas9/sgRNA LNPs co-administered with DIVERT-NP at 2:1 or 5:1 ratios. (C) Genomic DNA insertion/deletion percentages, (D) serum PCSK9, and (E) % change in plasma LDL-C, 10 days after Cas9/sgRNA LNPs co-administered with DIVERT-NP at 2:1 or 5:1 ratios

**Supplemental Document 1. Gal8 puncta quantification per nuclei Python script**

```
## Image Analysis Script for Gal8 Puncta Counting on a Per Nuclei Basis
## Claude was used in the generation of segments of this code
## All code was verified by authors
## Contact Email for Inquiries: savanp56@mit.edu

import os
import numpy as np
import matplotlib.pyplot as plt
import csv
from collections import defaultdict
from scipy.stats import ttest_ind

from aicspylibczi import CziFile
from scipy.ndimage import gaussian_filter, label as ndi_label
from skimage.morphology import white_tophat, disk, remove_small_objects
from skimage.feature import blob_log
from skimage.exposure import rescale_intensity
from skimage.filters import threshold_otsu

def load_czi_channel(file_path, channel_index=0, z_index=0):
    czi = CziFile(file_path)
    image, dims = czi.read_image()
    img = image[0, 0, channel_index, z_index, :, :]
    return img

def preprocess_image(img):
    img = rescale_intensity(img, out_range=(0, 1))
    smoothed = gaussian_filter(img, sigma=1)
    enhanced = white_tophat(smoothed, disk(3))
    return enhanced

def detect_puncta_log(enhanced_img, min_sigma=1, max_sigma=3, threshold=0.09):
    blobs = blob_log(enhanced_img, min_sigma=min_sigma, max_sigma=max_sigma, num_sigma=15, threshold=threshold)
    return blobs

def count_nuclei(nuclei_img, min_size=100):
    # Simple thresholding + labeling for nuclei count
    img_norm = rescale_intensity(nuclei_img, out_range=(0, 1))
    thresh = threshold_otsu(img_norm)
    binary = img_norm > thresh
    clean = remove_small_objects(binary, min_size=min_size)
    labeled, num_features = ndi_label(clean)
    return num_features

def analyze_czi_file(file_path, puncta_channel=0, nuclei_channel=1, z_index=0):
    # Load and detect puncta
    raw_puncta = load_czi_channel(file_path, puncta_channel, z_index)
    enhanced_puncta = preprocess_image(raw_puncta)
    blobs = detect_puncta_log(enhanced_puncta)

    # Load and count nuclei
    raw_nuclei = load_czi_channel(file_path, nuclei_channel, z_index)
    nuclei_count = count_nuclei(raw_nuclei)

    puncta_count = len(blobs)
    puncta_per_nucleus = puncta_count / nuclei_count if nuclei_count > 0 else np.nan

    return puncta_count, nuclei_count, puncta_per_nucleus

def analyze_folder_tree(parent_folder, puncta_channel=0, nuclei_channel=1, z_index=0):
    file_stats = []
    for root, dirs, files in os.walk(parent_folder):
        czi_files = [f for f in files if f.endswith(".czi")]
        if not czi_files:
            continue

        rel_path = os.path.relpath(root, parent_folder)
        if rel_path == ".":
            folder_name = os.path.basename(parent_folder)
        else:
            folder_name = rel_path.split(os.sep)[0]

        for fname in czi_files:
            fpath = os.path.join(root, fname)
            try:
                puncta_count, nuclei_count, ratio = analyze_czi_file(
                    fpath, puncta_channel, nuclei_channel, z_index
                )
                file_stats.append({
                    "folder": folder_name,
                    "filename": fname,
                    "puncta": puncta_count,
                    "nuclei": nuclei_count,
                    "ratio": ratio,
                })
                print(f"  Analyzed {fname} → Puncta: {puncta_count}, Nuclei: {nuclei_count}, Ratio: {ratio:.3f}")
            except Exception as e:
                print(f"  Failed to process {fname}: {e}")

    return file_stats

def summarize_counts(file_stats, output_csv="puncta_nuclei_summary_by_image.csv"):
    from collections import defaultdict
    import numpy as np

    folder_groups = defaultdict(list)
    for entry in file_stats:
        folder_groups[entry["folder"]].append(entry)

    with open(output_csv, "w", newline="") as f:
        writer = csv.writer(f)
        writer.writerow([
            "Folder", "Image Filename", "Puncta Count", "Nuclei Count", "Puncta per Nucleus"
        ])
        for entry in file_stats:
            writer.writerow([
                entry["folder"], entry["filename"], entry["puncta"], entry["nuclei"],
                round(entry["ratio"], 3) if not np.isnan(entry["ratio"]) else "NaN"
            ])

    # Console summary per folder
    for folder, entries in folder_groups.items():
        total_puncta = sum(e["puncta"] for e in entries)
        total_nuclei = sum(e["nuclei"] for e in entries)
        valid_ratios = [e["ratio"] for e in entries if not np.isnan(e["ratio"])]
        avg_ratio = np.mean(valid_ratios) if valid_ratios else np.nan
```

**print**(f"📁 {folder}: {len(entries)} files, Total Puncta: {total_puncta}, Total Nuclei: {total_nuclei}, Avg Puncta/Nucleus: {round(avg_ratio,3)}")

*# Perform t-tests against 'Untreated' group*

untreated = folder_groups.get("Untreated")

**if** untreated **is** None:

**print**("**\n**⚠️ 'Untreated' group not found. Skipping t-tests.")

```
        return

    untreated_ratios = [e["ratio"] for e in untreated if not np.isnan(e["ratio"])]
    if len(untreated_ratios) < 2:
```

**print**("**\n**⚠️ Not enough 'Untreated' samples for t-test. Need at least 2.")

```
        return

    print("\nOne-sided t-test p-values (H1: group mean > 'Untreated' mean):")
    for folder, entries in folder_groups.items():
        if folder == "Untreated":
            continue
        ratios = [e["ratio"] for e in entries if not np.isnan(e["ratio"])]
        if len(ratios) < 2:
            print(f" - {folder}: Not enough samples for t-test (need ≥2)")
            continue

        stat, pval_two_sided = ttest_ind(ratios, untreated_ratios, equal_var=False, nan_policy='omit')
        # One-sided p-value:
        if stat > 0:
            pval_one_sided = pval_two_sided / 2
        else:
            pval_one_sided = 1 - pval_two_sided / 2

        print(f" - {folder}: one-sided p-value = {pval_one_sided:.4e}")

if __name__ == "__main__":
    parent_folder = ""
    #insert parent folder name containing all images and subfolders
    #image files .czi should be grouped in folders by experimental group and then in a larger parent_folder
    #DAPI/Hoescht should be in channel 1
    #puncta should be in channel 0
    puncta_channel = 0
    nuclei_channel = 1
    z_index = 0
```

**print**(f"🔍 Scanning folder tree: {parent_folder}**\n**")

file_stats = analyze_folder_tree(parent_folder, puncta_channel, nuclei_channel, z_index)

summarize_counts(file_stats)
